# Functional clustering of U-Net filters as an explanatory method for segmentation models of maize leaves and vasculature

**DOI:** 10.64898/2026.12.12.773583

**Authors:** Diana Ruggiero, John E Fowler, Samuel Leiboff

## Abstract

Convolutional Neural Networks (e.g., segmentation architectures like U-Net) are widely applied to agriculturally relevant visual phenotyping tasks due to their ability to learn and efficiently perform custom image processing tasks. However, the trained models used for these tasks are often taken solely as utilitarian products and are treated as “black boxes.” Here we present interpretability analyses of two multi-class U-Net semantic segmentation models trained on custom datasets to identify veins and leaf compartments in images of maize leaves. To assess feature-detecting filter function across network components, we applied a suite of model interpretation techniques: activation mapping, visualizations generated through Activation Maximization, functional clustering of filters, and Grad-CAM adapted to filter clusters. We clustered filters using a reduced dimension latent space embedding of activation maps and produced spatialized representations visualizing differential activation depending on input. The two models showed different cluster structures, with the Vein Model filters clustering into two groups, and the Compartment Model clustering into ten. We probed the models using authentic and artificial input images to evaluate filter and cluster response, allowing us to determine that specific collections of filters are more sensitive to certain input features. Finally, we adapted Grad-CAM to functional filter clusters and used it to explain specific erroneous model decisions. Our study demonstrates the use of functional filter clustering as an approach to better understand agriculturally relevant A.I. vision models and showcases a set of tools in the Explainable A.I. (XAI) toolbox.

**Highlights:**

- Two multi-class U-Net segmentation models for crop phenotyping; 4 bn pixel dataset of maize leaf images with expert annotated tissue compartment and vein subtype masks
- Suite of XAI techniques applied to establish and validate functional collections of filters
- Spatialized representations of network filters visualizing differential activation on input
- Adaptation of Grad-CAM to feature-detecting filter clusters
- Functional filter groups used to interpret incorrect model output instances

## 1. Introduction

### 1.1 Leaf Vein Segmentation

Vascular traits in crop plants are of significant interest due to the importance of veins for photosynthetic and water-use efficiency. Plant veins, however, are difficult to quantify due to their organizational complexity and microscopic scale, making them a natural target for automated phenotyping efforts. From the early 2000s through the early 2020s the task of leaf vein segmentation was typically accomplished through the application of ‘classical’ computer vision techniques [1–8]. Recent approaches have incorporated neural networks, which offer inherent adaptability by learning from training examples. In a notable exception to this trend, one of the earliest leaf vein segmentation systems used both classical image processing techniques and a shallow feed-forward neural network as a fine pixel classifier [9]. This predates the Convolutional Neural Network (CNN) boom following the 2012 success of AlexNet [10], after which the application of deep neural networks to computer vision tasks became commonplace in industry and research, including the field of plant phenomics [11].

CNNs process image data by applying a series of feature-extracting ‘filters’ (or ‘kernels’), which typically work by calculating cross-correlations on pixel values with a small sliding matrix of learned parameters. Applications of CNNs to vein extraction are usually formatted as a semantic segmentation task in which each pixel is assigned to a specific class. U-Net [12] is a common CNN architecture for semantic segmentation consisting of complementary encoding and decoding blocks, and has been used to segment leaf veins across a variety of non-monocot species and research contexts [13–15]. Outside of the popular U-Net architecture, other CNN-based approaches have also been used for leaf vein segmentation [16–22]. Recent heightened interest in vision transformers has resulted in systems employing hybrid CNN/transformer architectures [19,21], and several studies have also explored CNN-based methods incorporating partially unsupervised vein segmentation to circumvent the need for high amounts of training data [17,22].

The maize leaf has multiple subtypes of veins (lateral, intermediate, small, and transverse) spanning three anatomically distinct leaf compartments (blade, auricle, sheath; Fig. 1a-e)[23]. Of existing classical segmentation approaches, GrasViq [7] was designed specifically to classify vein subtypes in the maize leaf, while Starch4Kranz [8] measured vein density in C_4_ plants. No existing neural network-based vein segmentation system is designed specifically for use on the parallel venation characteristic of grass leaves, and in general, vein segmentation models which are subtype specific [5–7,22] are less common than models with a single class for all veins. Because of the lack of work in this space, no interpretability or “Explainable A.I.” tools have been tested for neural network-based leaf vein segmentation models.

**Figure 1:**
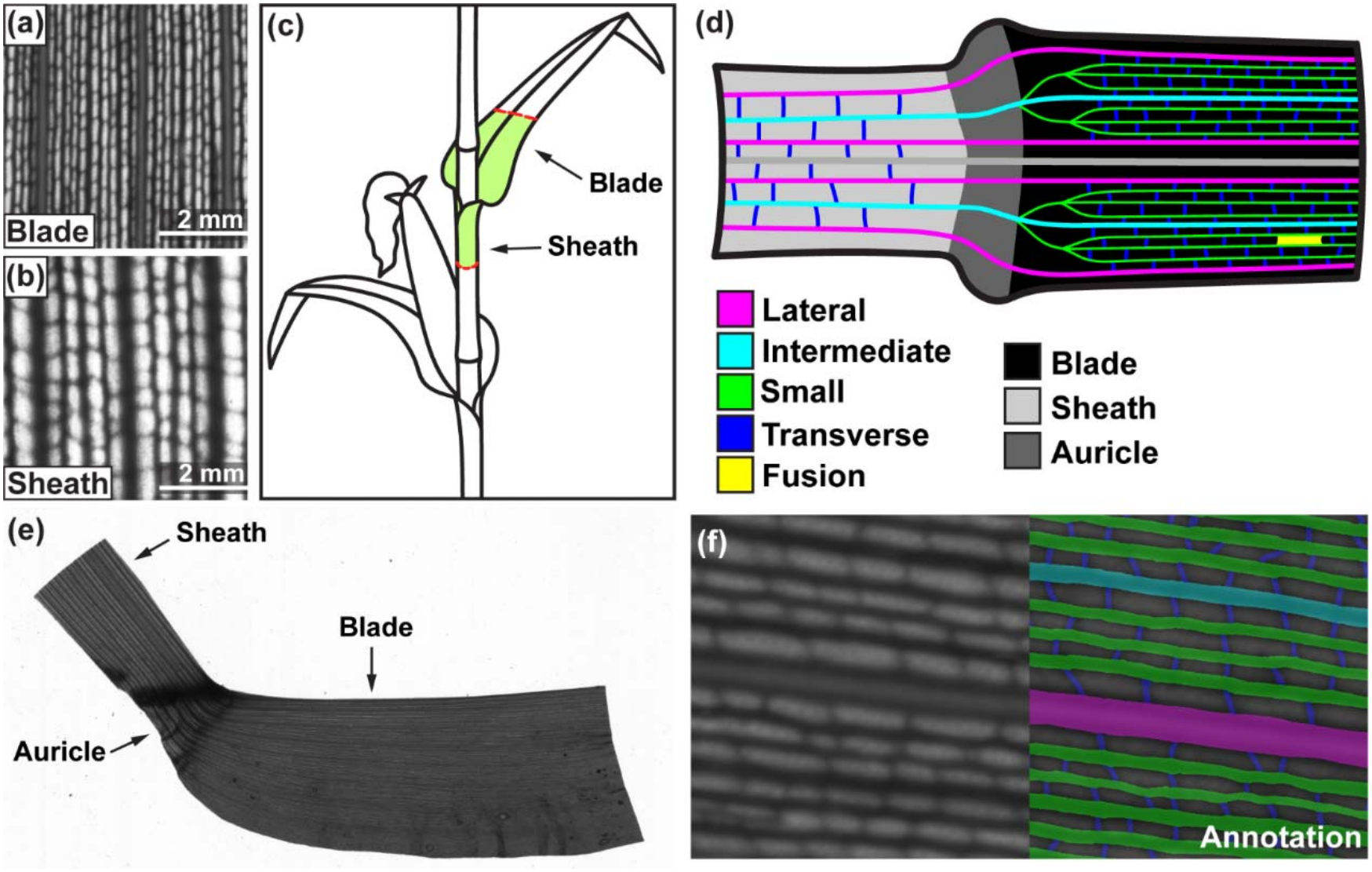
Creating the maize leaf Vein Dataset and Compartment Dataset for automated segmentation. **(a,b)** The maize leaf contains several vein subtypes that vary across multiple leaf compartments, e.g., the blade (a) vs. the sheath (b). **(c)** We sampled 100-175 mm of the maize leaf developmentally related to the primary ear (light green), including blade and sheath domains (arrows). **(d)** Schematic of five vein classes and three leaf compartments of the maize leaf. **(e)** Scanned images were cropped to a single leaf half with three compartments, ranging between 27,000 - 37,000 pixels wide and 9,000 - 18,000 pixels high. **(f)** Hand annotation of training data. Raw scan (left) vs. vein subtype annotation overlaid at reduced opacity (right).

### 1.2 Explainable A.I. Techniques for Segmentation Models

Explainable A.I. (XAI) is a research area and set of associated methods for generating humanly interpretable explanations for the behavior of artificial intelligence models, thereby revealing aspects within the black box of a given trained neural network. In the area of deep-learning facilitated plant phenomics, model interpretation of CNNs has been performed on classification models (reviewed in [24,25]). Interpretability analysis of plant segmentation models is rare—to our knowledge, Alarabawy et al. (2026) is thus far the only study to apply XAI techniques to a segmentation model deployed on close-range plant imagery [26]. Plant phenomics lags behind biomedicine in this respect, where XAI approaches are commonly used to interpret segmentation models (reviewed in [27]). To develop a novel interpretability approach for segmentation models, we applied multiple XAI techniques to two plant segmentation models with the goal of identifying feature-detecting filters and collections of filters. As part of this overall approach, we extracted filter activation maps, generated visualizations through Activation Maximization, and produced a spatialized representation of the network by clustering filters by function based on an embedding of activation maps. We then adapted Grad-CAM to validate feature sensitivities of these functional filter clusters.

Activation maps (or ‘feature maps’) display the activations of a given network filter when an input image is passed through the network [28]. The highlighted pixels show where the filter activates, serving both as a visualization of which image features a given filter is responding to, as well as showing what information is being passed on to the following layer by that filter. Therefore, an activation map for a filter can be considered a visualization of that filter’s ‘function’ within the context of a specific input image. Visualizing activation maps directly has been used to interpret plant diagnostic models [29,30], and clustering of filter activation maps has been used as a technique to identify redundant network filters as part of pruning-based model compression methods [31–34].

Activation Maximization (AM) is a generative method where pixel values of a constructed image are optimized to maximally activate a filter or collection of filters [35– 41]. These visualizations frequently contain likenesses of features found within the training dataset. We implemented this method as ‘global’ explanation of the features detected by specific network components, i.e., in a manner dependent on intrinsic model weights rather than as a response to a specific input image (a ‘local’ explanation) [27].

Grad-CAM (Gradient-weighted Class Activation Mapping) [42] is a post-hoc, gradient-based XAI method for generating heatmap visualizations of the features in an image to which a model’s class-specific output score is sensitive. Grad-CAM and related techniques have been applied to interpret plant phenomic and diagnostic classification models [30,43–53], in some cases serving as pseudo-segmentation method for the quantification of disease severity [45] or as pseudo-labels for weakly supervised segmentation [49]. Grad-CAM and related techniques have also been used to interpret biomedical segmentation models (reviewed in [27]). Typically, Grad-CAM heatmaps are generated from the last convolutional layer prior to model score output alone. Because the purpose of semantic segmentation is to evaluate individual pixels for class relevance, late-layer gradient weighted CAM heatmaps are often redundant with the CAM results highlighted by the final output segmentation [26,54–58].

### 1.3 Study Outcomes

Here we present two deep-learning computer vision models for semantic segmentation of veins and leaf compartments in maize, designed as part of a high-throughput phenotyping system for a large-scale genomic mapping study of quantitative vascular traits. Our multi-class, vein subtype specific U-Net segmentation model works on high resolution maize leaf scans, making it able to segment both large and small vascular features. We then conduct interpretability analyses for our two segmentation models using a suite of XAI techniques:

- We demonstrate filter specificity and increasing biological relevance across network layers via activation maps and generated Activation Maximization visualizations.
- We construct a spatialized representation of network filters by extracting and clustering latent embedding for each filter from a Convolutional Autoencoder (CAE) trained on activation maps from a set of input probe images using Uniform Manifold Approximation and Projection (UMAP) and calculating filter clusters from this projection.
- We probe clusters for their responses to different input images and generate visualizations from these clusters to determine the response of different network components in class-specific contexts, discovering groups of filters across the network which act as collective feature-detectors.
- We calculate Grad-CAM for the functional groupings of network filters determined through clustering, further validating cluster function by revealing feature sensitivities in specific class contexts. We show three case studies where Grad-CAM for functional clusters explains erroneous model predictions, providing otherwise hidden information about model decision-making.

## 2. Results

### 2.1 Training datasets for vein and leaf compartment segmentation, a resource for complex, multi-class segmentation tasks

We created two multi-class segmentation training datasets from scanned images of maize leaves: one which classifies four vein subtypes (Vein Dataset), and another which classifies the three leaf compartments (Compartment Dataset). Leaf samples spanning all three leaf compartments and major vascular features were collected from fully mature, post-flowering maize plants and were developmentally synchronized by selecting the leaf clonally related to the ear (Fig.1c-d). Leaf samples were prepared through staining, imaged to include all leaf compartments, and digitally cropped so each image included a single leaf half (Fig.1e, SFig.1, Methods – 4.1). We created training data by annotating the segmentation classes manually, or in later stages of model development by manually correcting imperfect output masks (Fig.1f).

The Vein Dataset has seven annotated classes, including the four vein subtypes (as in Fig.1d) and additional classes for NotVein (black, non-vascular leaf tissue), NotLeaf (orange, the background), and Fusion (yellow, anatomically anomalous ectopic vein tissue). This dataset includes annotated pixels exceeding 4 billion (4,229,517,086) from 43 different leaf images of varying sizes (SFig.2a). Pixel rarity by class is highly unbalanced, ranging from 56.9% for the orange NotLeaf background class, and less than 0.1% for the yellow Fusion class (SFig.2b). For training, each large image is broken up into square patch pairs, with each patch pair consisting of image and annotation components. This resulted in a total of 5,417 patch pairs of 700^2^ pixels, with 20% (1,083) of patch pairs set aside for validation (SFig. 2c, Methods – 4.2).

**Figure 2:**
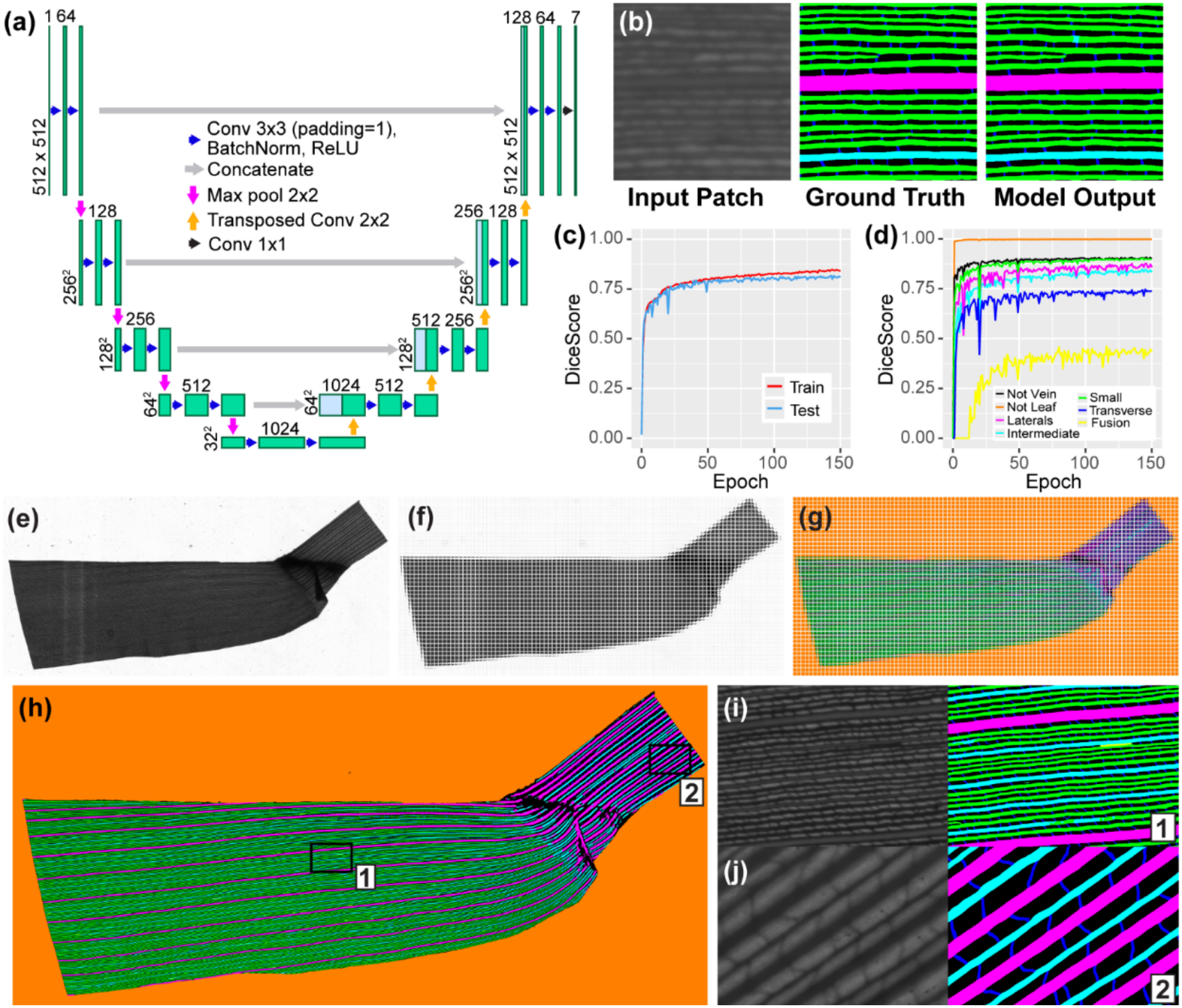
The Vein Model U-Net segments 7 classes in high resolution leaf images. **(a)** U-Net architecture takes a single channel 512^2^ image and outputs a 7-channel segmentation mask. **(b)** 512^2^ network input patch, ground truth training data patch, and trained model output segmentation mask. **(c)** Dice score (averaged across classes) of Train and Test set over training epochs show increasing model performance. **(d)** Dice score of Test set over training epochs of individual classes shows that the model learns more abundant classes earlier while rarer classes take longer and remain more challenging to accurately identify. **(e)** Leaf image prior to inference. **(f)** Leaf image broken up into square patches to pass through the model. **(g)** Image patches after inference. **(h)** Leaf image is reconstructed by stitching output patches together. **(i**,**j)** Detail of model output on blade region (i, inset h1) and sheath region (j, inset h2). Scanned images (left), model output segmentations (right).

The Compartment Dataset includes four classes: the three leaf compartments (as in Fig.1d,e), and the additional Background class (white). The Compartment Dataset encompasses 200 images and their annotations, which are downscaled to 2048×1152 pixels before training. The Compartment Dataset is not broken up into patches and is instead made up of downscaled images containing entire leaf halves, each of which is passed through the network in its entirety.

### 2.2 Trained U-Nets segment complex multi-class biological structures in leaf images

From these two datasets, we trained two separate U-Net models (‘Vein Model’ and ‘Compartment Model’) to solve the individual problems of segmenting vein subtypes and leaf compartments. For both models, we implemented a version of the U-Net architecture (Fig. 2a; SFig. 3a; Methods – 4.2).

**Figure 3:**
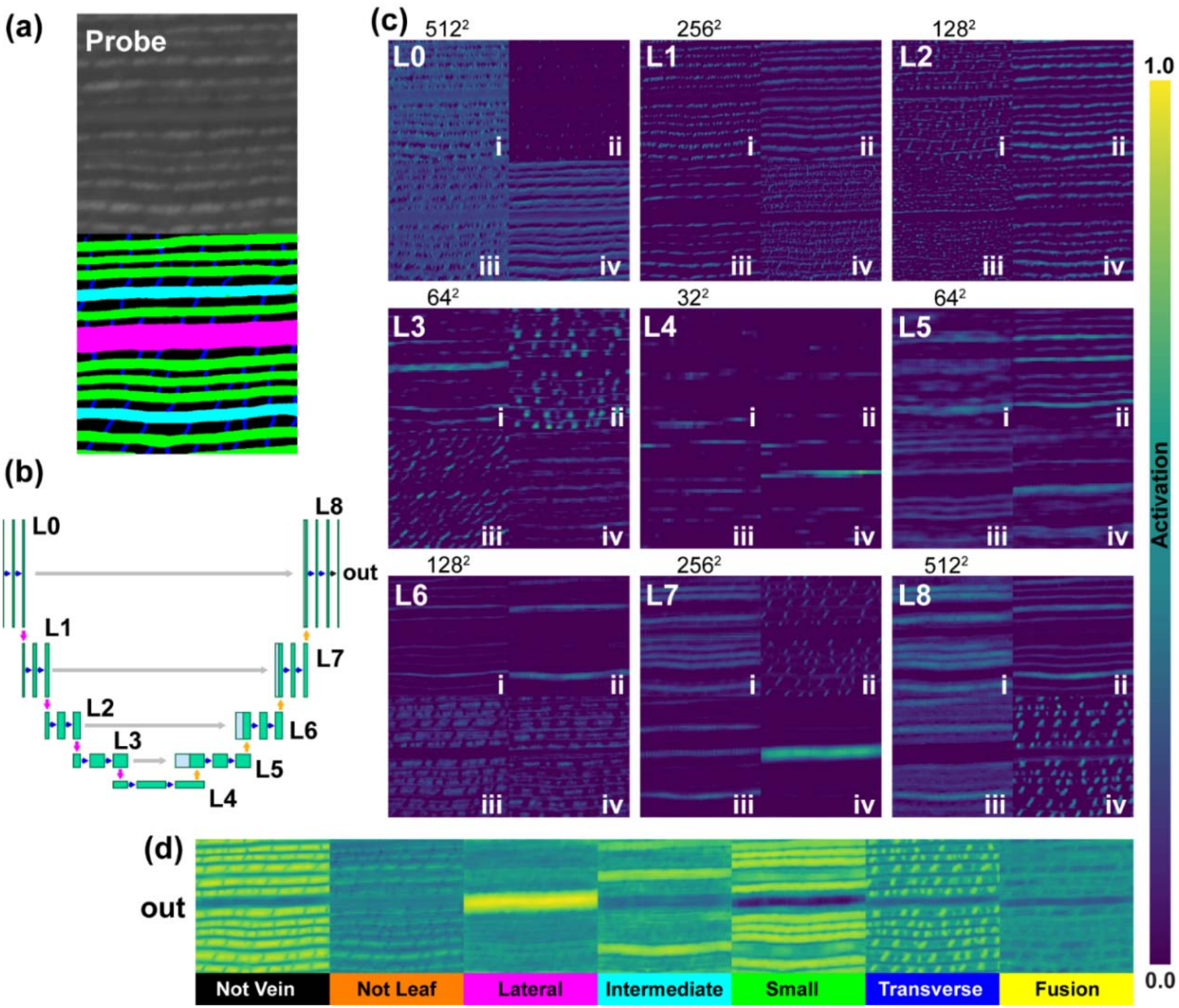
Individual filter activation maps show differential response to specific visual features across intermediate layers. **(a)** Probe image ‘P2’, (top) used for activation mapping; model output (bottom). **(b)** U-Net with layers L0 through L8 used for activation mapping. **(c)** Activation maps from layers L0 through L8 for four different selected filters per layer (i-iv) identify regions of the probe image which activate that specific filter. Activation maps show the diversity of detected features. Numbers (top left) indicate pixel dimensions of activation maps at each layer. **(d)** Activation maps for each of the seven classes at the output layer show final activation scores before results are collapsed into discrete segmentation classes. Relative activation score (0-1) blue-to-yellow color scale for (c, d) on the right.

The Vein Model U-Net takes in a single channel 512^2^ image and outputs a 7-channel 512^2^ segmentation mask (Fig.2a,b). After training for 143 epochs, the model had an average test set performance across classes of 0.816 (Dice score [59], Methods – 4.2) (Fig.2c), with class-wise performances ranging from 0.998 (Not Leaf) to 0.449 (Fusion) (Fig.2d). Charting the performance of the model on individual classes across epochs shows that the model learns more abundant classes (e.g., Not Leaf – orange) to a high degree of accuracy earlier in training whereas highly rare pixel classes (e.g., Fusion –yellow) take longer and remain challenging to accurately identify.

During inference, a leaf image is broken up into 512^2^ pixel patches which are passed through the model (Fig.2e-g). Segmented patches are then reconstructed (Fig.2h, Methods – 4.3), efficiently segmenting large, high-resolution images with microscopic features. The model successfully segments both the blade region, which uniquely includes the Small vein class (green) (Fig.2i, image and mask of inset h.1), as well as the sheath region (Fig.2j, image and mask of inset h.2).

The Compartment Model U-Net segments leaf compartments by taking in a single channel 2048×1152 leaf image and outputting a 4-channel segmentation mask (SFig.3a,b). After training for 164 epochs, the model had an average test set performance of 0.945 (Dice score) (SFig.3c), with class-wise performances ranging from 0.998 (Background) to 0.885 (Sheath) (SFig.3d). During inference, rather than breaking an image into patches, a full leaf image is substantially downscaled to the model input size of 2048×1152 pixels and passed through the network for segmentation (SFig.3e). In downstream phenotyping applications, combining the information from the output masks of these two segmentation models allows traits derived from vein segmentations to be localized to specific compartments.

### 2.3 Individual filter activation maps show differential responses to specific features across model layers

As an initial interpretive step in our investigation of the Vein Model, we produced activation maps from filters across the interior layers of the network to evaluate responses to specific image features. We used five separate probe images to represent the diversity of leaf image features and visual contexts (Fig.3a, Probe (P2); SFig.4, P1, P3, P4, P5). Activation maps were output from the second of two convolutional operations occurring after ReLU gating and prior to each max pooling or transposed convolution step across nine interior layers of the U-Net (Fig.3b), resulting in 2944 filter activation maps for a given input probe image. Depending on the layer position in the encoder-decoder sequence of the U-Net, the size of the activation map ranged from 512^2^ pixels (L0,L8) to 32^2^ pixels (L4).

Example activation maps from each layer show a diversity of detected features (Fig.3c). Comparing activation maps produced with the same filter for across probe images further demonstrates a level of feature specificity (Fig.3c; SFig.4, L0-L8, i-iv). For example, L6ii shows a strong activation for intermediate veins (Cyan) across probe images regardless of their orientation (Fig.3c; SFig.4a-c). However, while filter L5ii detects small and intermediate veins when they are positioned horizontally (Fig.3c; SFig.4a,b), it does not do so when they are positioned diagonally, instead showing a preference for transverse veins in this context (SFig.4c). These activation maps also show that feature detection becomes increasingly biologically relevant as the network layer gets closer to the output (e.g., L0iii vs. L8ii).

In addition to the interior layers, we also produced activation maps for the final output layer (Fig.3d; SFig.4a-d, out). These maps represent the final probabilistic activations before results are collapsed into discrete segmentation classes and can be viewed as confidence scores for each class for each pixel. These activation maps show regions of the input where the model has less confidence in its classification—for example, the Small class output activations show a mild activation in response to the Intermediate veins in certain probe contexts (Fig.3d; SFig.4b).

### 2.4 Visualizations generated through Activation Maximization show progressively complex features at successive network layers

We generated visualizations through Activation Maximization (AM) by iteratively optimizing the pixels of an image of random noise to maximize the activation of specific components of the trained neural network as a way of qualitatively understanding network subcomponent function (Fig.4a). Comparing generated visualizations for individual filters across interior layers (Fig.4b, L0-L8, i-iv, filters as in Fig.3c) shows that visualizations for filters in earlier layers are made of more basic/foundational geometric features such as lines and dots, whereas those for filters in later layers more closely resemble biological features found in veins.

Visualizations associated with each model output class were generated by maximizing class-specific activations from the class segmentation output layer (i.e., the class logit scores) and resulted in characteristic patterns for each output class (Fig.4c, from Fig.3b, ‘out’.). However, we found that these visualizations do not always resemble the output class features as they appear in the training images (e.g., Lateral, Transverse, and Fusion classes). Individual class AM visualizations lacked the spatial organization of features which was present within training images and detected by activation mapping (Fig. 4c vs. Fig. 3d).

**Figure 4:**
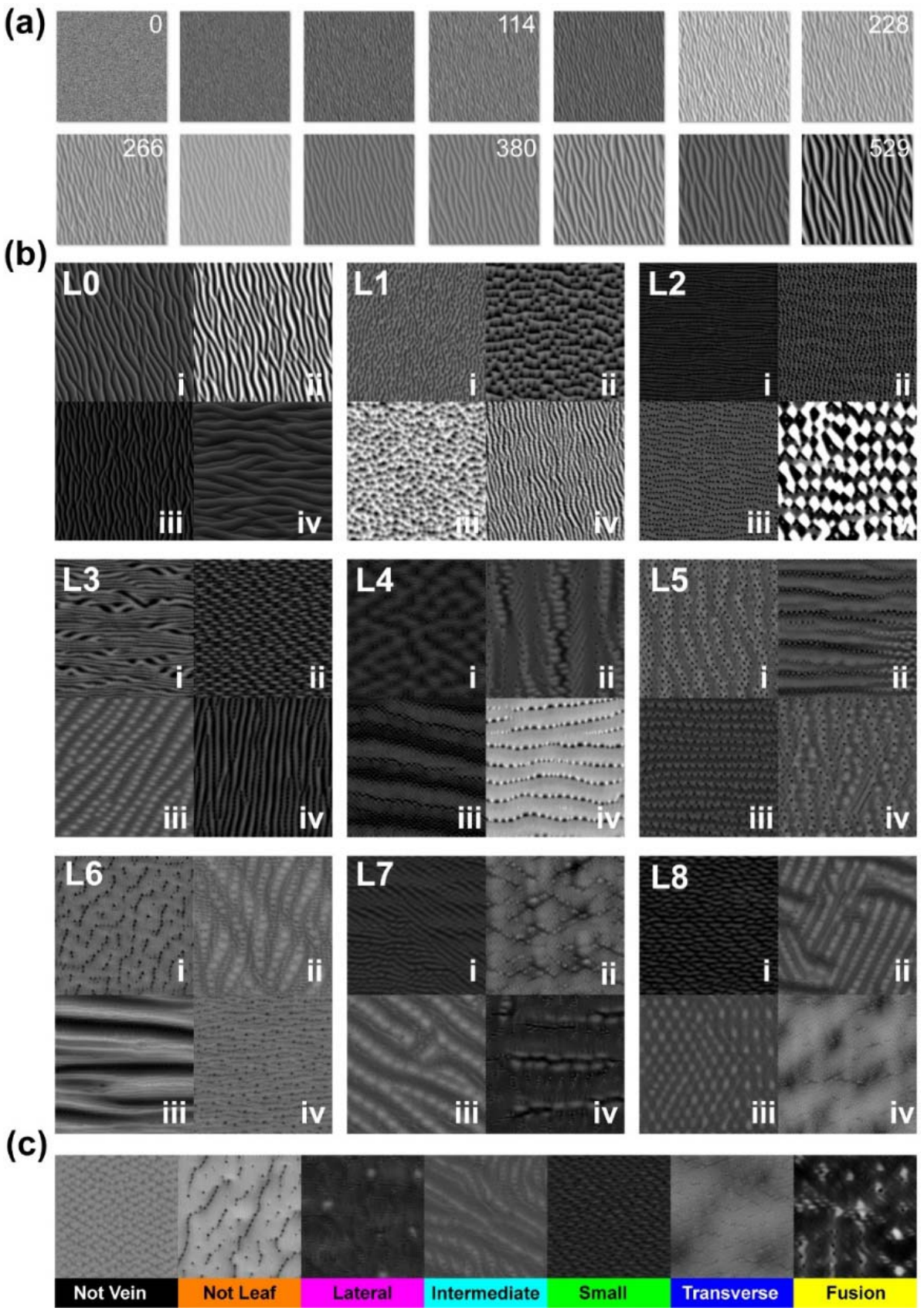
Visualizations generated through Activation Maximization show progressively complex features detected at successive network layers. **(a)** Visualizations are generated by iteratively optimizing pixel values of an image to maximize activation across specific parts of the neural network (iteration number, top right). Image shows optimization process for individual filter in L0. **(b)** Generated feature visualizations for four individual filters from layers L0 – L8. Filter visualizations from earlier layers show more basic features such as lines and dots (e.g., L0ii, L1ii, L2iv), whereas visualizations from later layers start to resemble biological features found in veins (e.g., L5i, L7iii, L8i). Labeled filters (i-iv) for each layer are the same as in Fig. 3c. **(c)** Generated visualizations for output classes are optimized on the final output score for each class.

To assess the relationship between activation maps and AM visualizations, we performed a direct comparison between the set of probe activation maps and AM visualizations for the same network filters (SFig.5). We found that the features in the generated visualizations were filter specific and often resembled those highlighted in the activation maps. For example, AM visualizations from an early edge detecting filter show basic lines (SFig.5, L0), whereas a later lateral vein detecting filter can generate thick horizontal features resembling lateral veins with transverse vein-like connections between them (SFig.5, L5).

### 2.5 UMAP of embedded filter activation maps for Vein Model clusters into two main groups

To understand the functions of filters across the model collectively, we plotted the relative relationships of filters using Uniform Manifold Approximation and Projection (UMAP) by training a Convolutional Autoencoder (CAE) on the filter activation maps for our set of five probe images, extracting the reduced dimension latent space embedding of each filter, and projecting those embeddings (Fig.5). We chose UMAP due to its ability to visualize group structure in high dimensional data and used a CAE in the dimensionality reduction process to better incorporate the spatial information present within the activation maps. The CAE input is a 5-channel 128×128 image stack for each of the 2944 filters observed across network layers (Fig.5a, b-Actual). Each of the five channels is a given filter’s activation map for one of the probe images, encoding activation information over a variety of image contexts (Fig.5b, P1-P5). The autoencoder is trained to reconstruct this same image stack (Fig.5a, b-Recon.) from a learned 128-dimension embedding (Fig.5a, Embedding - visualized as 16×8 rectangle) which is then plotted in the UMAP (Fig.5c).

**Figure 5:**
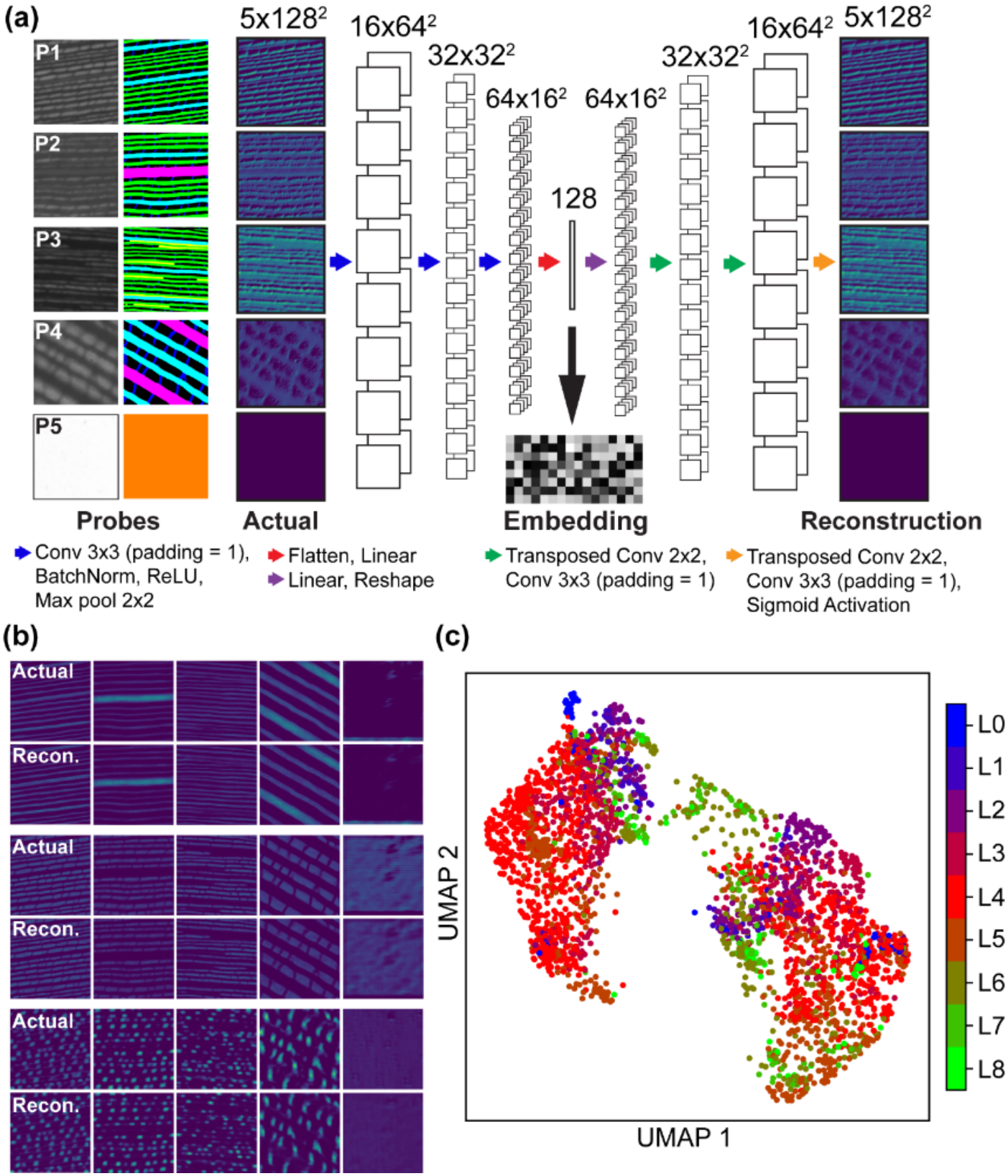
Convolutional autoencoder reduces dimensionality of activation maps for UMAP visualization of filter function. **(a)** Activation maps from five probe images (P1-P5) are used to construct a 5-channel 128×128 image stack for each of the 2944 filters observed across 9 network layers. Convolutional autoencoder architecture (CAE) reconstructs a set of input activation map images from a 128-dimension latent embedding (here shown as a 16×8 rectangle of grey values, black arrow). **(b)** The trained autoencoder can reconstruct the input activation map images (Actual, image sets from three example filters) from the learned 128-dimension latent embedding (Recon., three example filters). **(c)** Latent embedding plotted as a UMAP spatializes network filters according to different functions derived from probe activation maps (Color, filter layer).

The resulting UMAP for the Vein Model clusters filters into two main clusters, C0 and C1 (Fig.6a; Methods – 4.7). To assess the features detected by each cluster, we generated AM visualizations maximized across all filters in each of the two clusters, resulting in dark crisscrossing features from cluster C0, and lighter, less distinct details from cluster C1 (Fig.6a - C0, C1). Filters from each layer are present in both clusters, although filters from later layers are more abundant in C1 (Fig.6b). Sampling activation maps from ten random filters from both clusters showed that filters from C1 had a clear activation preference for P5, the probe featuring the white background (Fig.6c).

**Figure 6:**
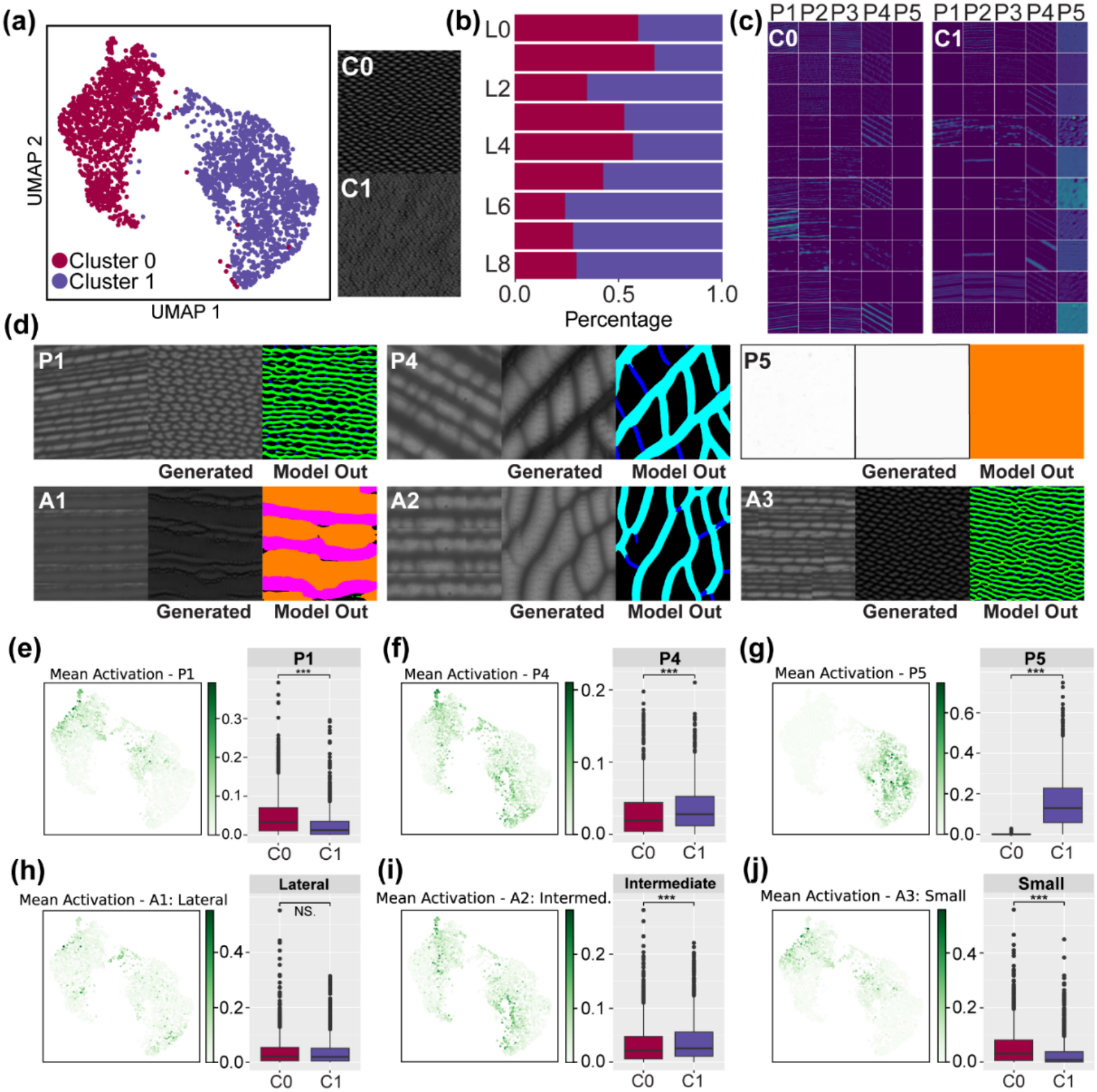
Vein Model filters activate in response to characteristic biological and visual features in a two-cluster arrangement. **(a)** UMAP of Vein Model filter activation maps separates into two major clusters (left). Generated AM visualizations for the collection of filters in each cluster (right), Cluster 0 (C0, red) and Cluster 1 (C1, purple). **(b)** Percentage of filters in each cluster per network layer (C0 - red, C1 - purple). **(c)** Activation maps from random selection of ten filters from each cluster C0 and C1. Note the activation on P5 (5^th^ column) in C1 filters and not in C0 filters. **(d)** Input probe images (subpanel left), generated AM visualizations using the top 2% of filters by Mean Activation for each probe (subpanel center), and model output segmentation of the AM visualization (subpanel right) for authentic probes P1, P4, P5, and artificial probes A1, A2, A3. **(e-j)** Mean Activation plots for authentic (e-g) and artificial (h-j) probe images show distinctive localization of responses to different features. For each panel: Filters in UMAP plot colored green by corresponding Mean Activation to the probe (left), boxplots comparing filter Mean Activations between each cluster (right). Student’s t-Test; ***: p-value ≤ 0.0001, N.S: p-value > 0.1.

We next analyzed these clusters of network filters using the original five probe images (Fig.6d for P1,P4,P5; SFig6.a for P2,P3), as well as a set of three artificial probe images designed to isolate specific vein classes (Fig.6d, artificial probes isolating Lateral (A1), Intermediate (A2), and Small (A3)). To assess cluster function quantitatively, we used the Mean Activation score of its filters in response to a specific input image to represent the overall strength of network filter response (See Methods, 4.7). To validate the ability of the Mean Activation score to meaningfully capture filter response to an input probe, we produced AM visualizations optimized over the top 2% of filters by Mean Activation for each probe image. These visualizations show a reconstruction of the dominant features in each image that in some cases could pass as genuine domain images produced from biological samples (Fig.6d and SFig.6a, ‘Generated’). Running the Vein Model on these AM visualizations in inference mode produced masks containing relevant subtypes (Fig.6d, ‘Model Out’), demonstrating that selecting filters with the top 2% Mean Activation scores captures enough information to generate subtype-specific vein features. Intriguingly, the AM visualizations for the artificial probe images designed to target specific vein subtypes (Fig.6d, A1-A3) resemble their target classes more than visualizations generated for the class output score alone (Fig.4c), particularly in their spatial organization. This is likely because the artificial probe AM visualizations are being optimized for multiple contextually relevant features at once (both vein and non-vein), all captured by Mean Activation score.

Next, we applied Mean Activation for each probe image across UMAP clusters, yielding distinctive patterns of differential filter activity across C0 and C1, and a spatialized difference in neural network activity in response to each specific input (Fig.6e-j). Cluster C0 showed significantly higher mean activation in response to all images featuring authentic or artificial instances of the Small vein class found in the blade (Green; Fig.6e,j – P1, A3; SFig.6b,c – P2, P3). Cluster C1, in contrast, had a weaker response to Small veins and showed significantly higher activation in response to the NotLeaf background class (Orange; Fig.6g - P5), to which C0 had almost no measurable response. Both clusters activated in response to images from the sheath featuring real or artificial Intermediate veins (Cyan; Fig.6f,i – P4, A2), although C1’s response was significantly higher. The clusters showed no significant differential response to the artificial probe designed to isolate Lateral veins (Fig.6h – A1). These results indicate that the primary difference in cluster function is that C0 preferentially responds to small veins in the blade, C1 overwhelmingly contains filters responding to the white background, and other features (vascular and otherwise) are detected by a mixture of filters across these two clusters.

### 2.6 Filter clusters of the Compartment Model are more numerous and functionally distinct

We performed the same sequence of interpretability analyses on the Compartment Model, including activation mapping (SFig.7) and training a CAE on the filter activation maps from a set of three probe images selected for a different balance of leaf compartments (SFig.8, P1-typical ratio of blade and sheath, P2 - larger sheath, P3 – larger blade). Clustering the CAE’s latent embeddings of the Compartment Model filter activation maps resulted in a total of ten clusters with a structure more influenced by network layer (Fig.7a,b), rather than a simple two-group structure observed for the Vein Model. The cluster composition of each layer split into at least two clusters, with some layers (L4,L6) having filters spread across up to seven clusters (Fig.7c). Sampling eight random activation maps for each cluster shows specific leaf features appear in specific clusters: Blade features are apparent in C0-C3 and C8, Sheath and Auricle in C4-C8, and Background in C3-C5 and C9 (SFig.9a). Comparing the AM visualizations generated for each of the ten clusters (Fig.7d) to the those generated for the four output class scores (Fig.7e) further suggests that certain clusters are contributing to the identification of particular class regions—for example, the C1 and C2 images resemble the Blade class visualization, and the C6 image resembles the Auricle pattern.

**Figure 7:**
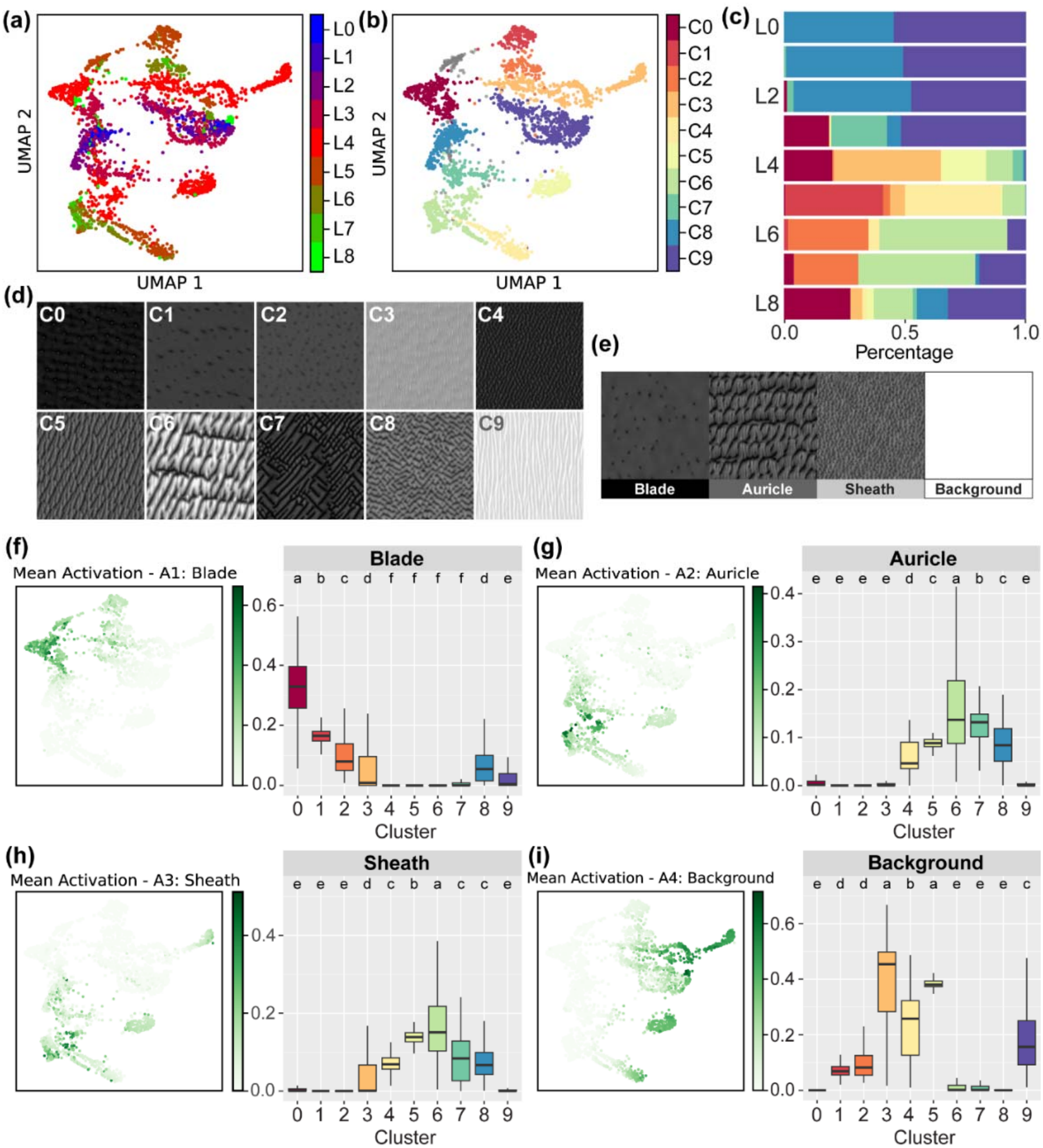
Compartment Model filters organize into a series of ten functionally separable clusters. **(a)** UMAP of Compartment Model filter activation map embeddings shows greater separation by filter layer than the Vein Model. (Color, layer identity L0-L8). **(b)** Embeddings cluster into ten groups, a more separable structure than the Vein Model. (Color, cluster identity C0-C9). **(c)** Cluster assignment per layer shows a mixture of clusters per layer. Cluster distribution per layer shifts, with certain clusters represented more in earlier or later layers (e.g., L0-L2 filters mostly in C8, C9; L6-L7 mostly in C2, C6). **(d)** Generated AM visualizations for each of the Compartment Model filter clusters (C0-C9). **(e)** Generated AM visualizations for output classes show distinctive texture patterns for each compartment class. Some cluster visualizations (d) resemble the patterns of output classes shown in (e), suggesting that these clusters of filters play an important role in identifying that class. E.g., C6 patterns resemble Auricle; C1-C2 resemble Blade. **(f-i)** Mean Activation plots for four artificial probe images designed to isolate each compartment class. For each panel: Filters in UMAP plot colored by corresponding Mean Activation to the probe (left), boxplots comparing filter Mean Activations between each cluster (right). Artificial probes designed to target specific compartment classes: Blade (A1, f), Auricle (A2, g), Sheath (A3, h), and Background (A4, i). Significance assessed with ANOVA and Tukey-Kramer, letters identify distinct groups in each boxplot.

Performing a Mean Activation analysis of the Compartment Model clusters provides an explicit indication of which filter clusters are focused on detecting specific class-relevant features. (SFig.9b,c; Fig.7f-i). Unlike the Vein Model, the original probe images (P1-P3) for the Compartment Model each contain all four output classes. Filters across the entire network activate in response to all three probe images in a similar way, not showing strong activation preferences in certain clusters relative to one another (SFig.9b,c). The artificial probes designed to mimic individual classes (A1-A4), however, show high cluster specificity (Fig.7f-i). Because the Compartment Model classes appear as large, uninterrupted regions, it is possible to create artificial probes that fully consist of one isolated class (SFig.9d, A1-A4). The resulting UMAPs and boxplots show very isolated mean activations among certain subsets of filters, giving a distinct cluster activation pattern for each class. Corroborating and extending the findings from the cluster AM visualizations and random activation map sampling, the mean activation scores on the isolated probes strongly suggest that blade features are detected by C0-C3 + C8-C9, auricle features by C4-C8, sheath features by C3-C8, and background features by C1-C5 + C9. Notably, other than C3, the same set of clusters activate in response to the Sheath and Auricle artificial probes (A2, A3). The AM visualizations for the class-specific artificial probes strongly resemble those generated from the output class scores (SFig.9d, ‘Generated’; Fig.7e) and are also classified by the model as consisting of their intended class (SFig.9d, ‘Model Out’).

### 2.7 Cluster Grad-CAMs validate feature sensitivities of functional filter groups

To further validate the feature detecting function of the filter clusters for our two models, we generated cluster-specific Grad-CAMs (Fig.8). Grad-CAM works by summing the activation maps across a set of network filters, where each activation map is weighted by its average gradient with respect to some scalar target value, typically the output score of a specific target class. Following [60], we used the sum of the output score for a class across all pixels as the scalar target for gradient calculation (see Methods – 4.8). We normalized cluster Grad-CAM visualizations across clusters to allow for inter-cluster comparison of sensitivity to specific features. In this context, a high heatmap score indicates a region where changes in activation would lead to a larger change in the summed output score for a class relative to both the other areas of that image and the other results across clusters for that class and probe. We output separate Grad-CAMs for both positive and negative gradient components for each class for each model to observe feature sensitivities in both class supportive and class suppressive contexts (Fig.8a, Vein Model Positive; SFig.10, Vein Model Negative; Fig.8c,d, Compartment Model Positive and Negative).

**Figure 8:**
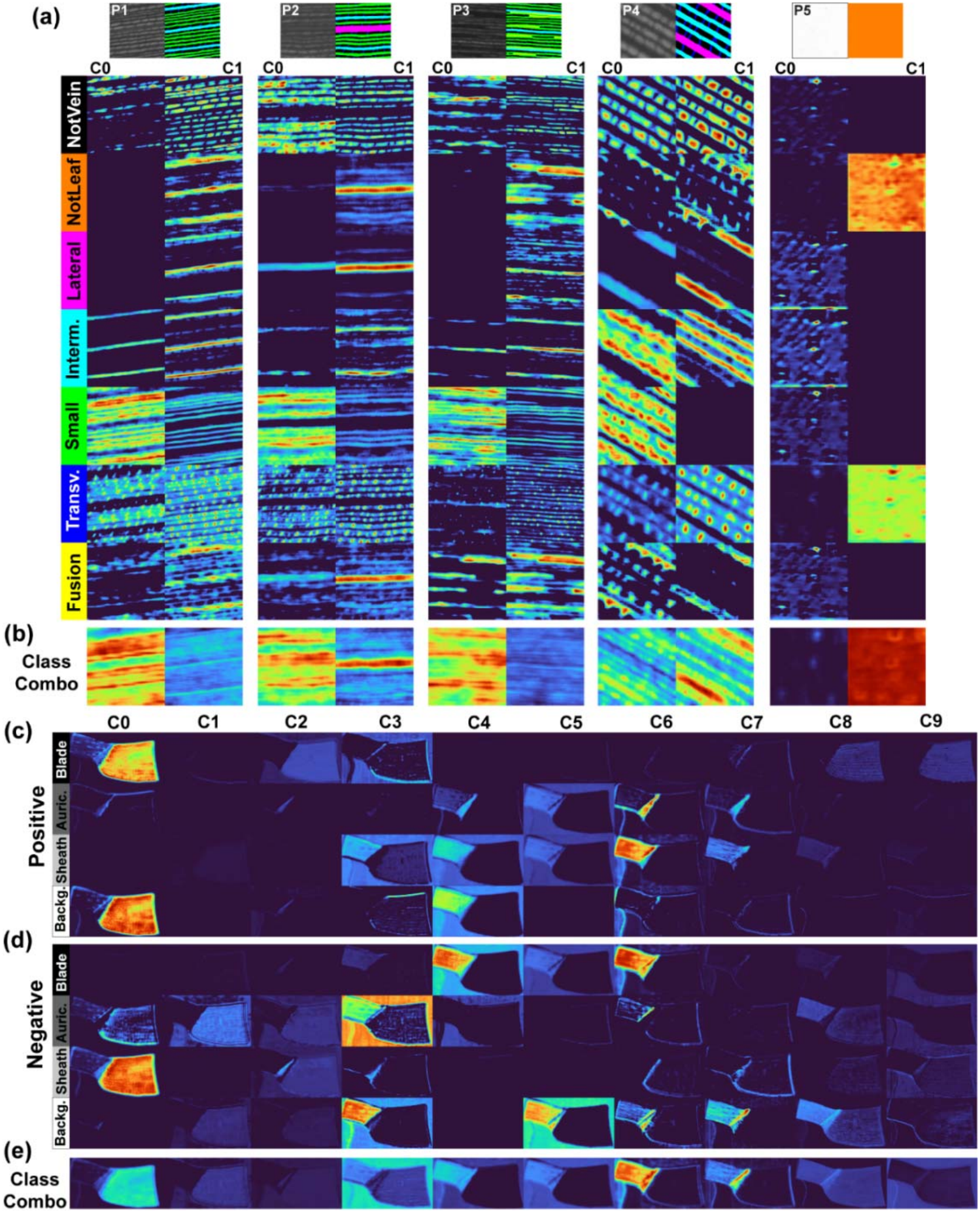
Grad-CAM heatmaps calculated for each cluster validates clusters as feature detection modules. **(a)** Vein Model cluster Grad-CAM heatmaps for each probe (P1-P5) for each class. Clusters C0 and C1 show differential sensitivities to features in different class contexts. Heatmaps are normalized across the two clusters C0, C1 individually for each class and probe. **(b)** Vein Model cluster Class Combination heatmaps for each probe summarize differences in feature sensitivities across class contexts. **(c)** Compartment Model cluster Grad-CAM heatmaps for probe (P2) for each class, positive gradient component. **(d)** Compartment Model cluster Grad-CAM heatmaps for probe (P2) for each class, negative gradient component. **(e)** Compartment Model cluster Class Combination heatmaps summarize differences in feature sensitivities across class contexts. Heatmaps are normalized across the ten clusters, individually for each class. Colormap: blue to red rainbow spectrum mapping low to high sensitivity (relative).

Cluster Grad-CAMs for each of the five probe images (P1-P5) for the Vein Model corroborate our prior conclusion that C0 is more sensitive to small vein features than C1, both when supporting the Small class (Fig.8a, Small) and also when acting in a suppressive context for other longitudinal vein classes (SFig.10, Intermediate, Lateral). As expected, C1 exhibits high sensitivity to the white background probe (Fig.8a, P5). Both clusters show sensitivity to the remaining features, including interveinal space, transverse veins, intermediates, and laterals.

To visualize a single, cross-class sensitivity map which considers both positive and negative gradients for all classes for each cluster, we calculated a ‘Class Combination’ gradient-weighted activation map (Fig.8b; Methods – 4.8). Normalized between clusters, this shows the difference in sensitivity to salient features, further corroborating our conclusion that the Vein Model’s C0 contains filters more sensitive to small veins, and C1 contains filters strongly sensitive to the white background.

Applying the cluster-specific Grad-CAM method to the Compartment Model shows feature sensitivity similar to Mean Activation scores on the single-class artificial probe images (Fig.8c-e). Our prior conclusion that blade features are detected by C0-C3 + C8-C9, auricle features by C4-C8, sheath features by C3-C8, and background features by C1-C5 + C9 are supported by the Grad-CAMs shown for P2, although there is some sensitivity of C0/C2/C3 to auricle regions and C6/C7 to areas of the background that are not reflected in the artificial probe Mean Activation scores. The cluster Grad-CAMs (and the associated class combination images) also make visible the polysemantic nature of the clusters, as they each show some sensitivity to features characteristic of more than one class. Results thus demonstrate that filter cluster Grad-CAMs can be used to validate differential feature sensitivities of network components.

### 2.8 Case studies show that functional filter groups can explain specific model decisions

We investigated three cases of misattributed Compartment Model outputs, assessing whether Grad-CAM calculated on filter clusters could help explain specific segmentation decisions. We calculated class-contrastive Grad-CAMs (Methods - 4.8) to analyze three instances of incorrect Blade class attribution within an imaged area of all sheath. These class-contrastive heatmaps highlight regions of the image where filters show higher sensitivity with respect to one class score in direct opposition to a second class score. and are therefore suited to analyzing incorrect class attributions.

In Case 1 (Fig.9a-g), the late-layer Grad-CAM (L8) calculated using Blade vs. Sheath scores highlights a region that closely overlaps the incorrect segmentation (Fig.9c,d). We further explored the cluster Grad-CAMs for the blade-responsive C0 (Fig.9e) and C9 (Fig.9f) using Blade vs. Sheath scores and highlighted a more specific area within the incorrectly segmented region, appearing sensitive to certain areas between lateral veins. A similar result was generated by class-contrastive Grad-CAMs from an intermediate layer (Fig. 9g), suggesting that model internal layers can reveal similar levels of information as functionally clustered filters. However, the established functional identity of the clusters (Fig.7) provides additional context supporting this explanation (i.e., C0 and C9 are blade-detecting clusters, giving additional weight to our understanding of the highlighted regions as ‘misperceived’ as blade). Taken together, these results suggest that the Compartment Model misattribution in Case 1 may in part be explained by a high local density of intermediate veins (Fig.9b), biologically more characteristic of the leaf blade (Fig.1a, b). A similar result, where an area of the sheath in between lateral veins is misperceived by blade-detecting clusters, is also found in Case 2 (SFig.11).

**Figure 9:**
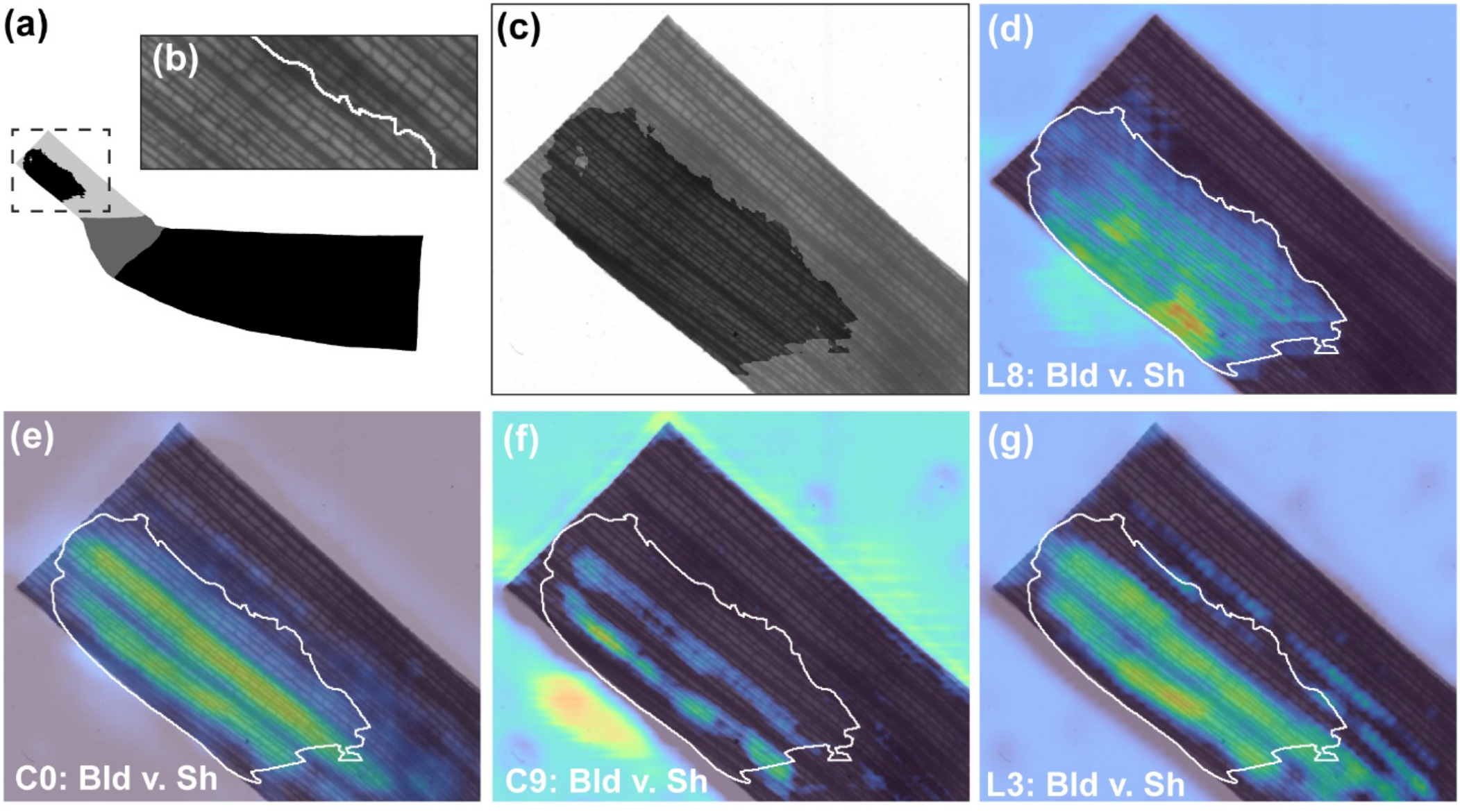
Case study of incorrect segmentation demonstrates cluster Grad-CAM visualizations can help explain localized model decisions. **(a-g)** Case study shows area between lateral veins with dense intermediates to be detected as ‘blade-like’, leading to class confusion. All pictured Grad-CAMs calculated by contrastive Blade vs. Sheath scores. See also SFig.11 for Case Study 2. **(a)** Case Study 1: Region of sheath incorrectly segmented as Blade. Box, inset region for (c). **(b)** Detail of incorrectly segmented region, left of mask boundary (white). **(c)** Inset showing segmentation mask overlaid original leaf scan. **(d)** Late-layer (L8) Grad-CAM redundantly highlights the same region as the output segmentation mask. **(e)** Blade-detecting cluster (C0) Grad-CAM highlights the regions between the lateral veins, where the intermediate veins are more dense. **(f)** Blade and background detecting cluster (C9) Grad-CAM also highlights regions between lateral veins. **(g)** Intermediate-layer (L3) Grad-CAM shows similar sensitivity pattern to C0 (e). All contrastive Grad-CAM heatmaps here normalized on a per image basis. Colormap: blue to red rainbow spectrum mapping low to high sensitivity.

In Case 3 (SFig.12), although the misattributed area again consists of Blade class called within the sheath, the cluster Grad-CAMs suggest a different underlying reason for incorrect segmentation than in Cases 1 and 2. The misattributed region was highlighted by the cluster Grad-CAM for background-sensitive C3 when calculated as Background vs. Auricle scores (SFig.12f). Unlike Cases 1 and 2, this region was not highlighted within intermediate layer Grad-CAMs (SFig.12g). However, a biologically informed interpretation of how this confounding region contributes to the misattribution is not apparent.

## 3. Discussion

### 3.1 Two multi-class U-Net segmentation models extract maize veins and leaf compartments

The difficult task of extracting subtypes of microscopic maize leaf vasculature across leaf compartments is here addressed with a pair of complex multi-class U-Net semantic segmentation models. This pair of U-Net models use two annotated datasets and models that consider the same raw image data in different ways and at different scales. These models can function together within a larger phenotyping system for measuring agriculturally relevant vascular traits in a critical crop plant, enabling the assignment of phenotypes derived from the Vein Model to specific maize leaf compartments via the Compartment Model. This assists in interpreting vascular phenotypes more globally, as the three compartments have distinct vascular patterns.

### 3.2 Suite of XAI approaches interpret segmentation models by organizing network filters into functional groups

Interpretability analyses of plant segmentation models are rare. Here we applied activation mapping, Activation Maximization to generate informative visualizations, functional filter clustering, and Grad-CAM adapted to the filter clusters as a set of XAI approaches to interpret our two models. These techniques together were used to separate network components into functional clusters, to validate the function of each cluster, and then to provide visual explanations for incorrect model decisions.

Activation mapping and visualization generation through Activation Maximization (AM) demonstrated both filter specificity and how detected features become closer to biologically relevant output classes through progressive network layers. Both techniques were then used in additional capacities: activation mapping provided the image input for the filter embedding and clustering, and AM visualization was leveraged both to corroborate cluster function as well as illustrate the validity of the Mean Activation metric as being information-rich when taken across filters.

Our method of visualizing functional differences among filters by UMAPs of autoencoded activation map embeddings resulted in a spatialized representation of the network components distinct from the layers of the U-Net model. This assisted in identification of functional clusters of filters, i.e., ‘areas’ of the network activating in response to certain input probes (both authentic and artificial) and which were statistically distinct in Mean Activation across filters. Cluster function was further understood and corroborated through comparing cluster Grad-CAMs, showing where within the input images each cluster was sensitive with respect to specific class output scores. While the Vein Model filters clustered into two main groups, the Compartment Model filters clustered into ten groups with a higher separability by layer, suggesting U-Net architectures trained on different datasets can be associated with highly distinctive organization.

While the convention to derive Grad-CAM heatmaps from the last convolutional layer prior to model score output is common and appropriate for classification models (as classificatory predictions alone provide no spatial information), it is an underpowered explanatory method when deployed on segmentation models, which by design are already evaluating the class-relevance of individual pixels. This redundancy is sometimes addressed by looking at Grad-CAMs for earlier layers [54,57]. Our case studies demonstrated that calculating Grad-CAM on functional filter clusters can also provide explanations of segmentation model behavior that are not redundant with the output segmentation, in contrast to late-layer Grad-CAM. These explanations can guide retraining priorities, empowering researchers to extend training datasets in a targeted manner with examples addressing specific features that confuse functional filter groups.

The promise of ‘explainable AI’ is an increased understanding of why a deep-learning model arrives at a specific decision. Our approach provided explanations for specific incorrect model decisions by first establishing expectations for the features detected by specific network components (filter clusters) through multiple post-hoc methods (feature visualization, spatialized Mean Activation analysis, and comparative Grad-CAM), and then by looking at how those specific expectations were violated in cases of mistaken segmentation. This does not eliminate the potential misinterpretation of visual outputs in ways plausible for humans but ultimately misrepresentative of model decision making. However, employing multiple complementary methods for evaluating the function of filter groups provides additional empirical backing to any one given qualitative judgment of a visual result.

### 3.3 Differences Between Models and Resulting Cluster Structure

Clustering the embedded filter activations of both the Vein Model and Compartment Model raises the question of why the cluster structure differs, despite the architectural similarity. In the Vein Model clustering, filters from all layers of the network fell into one of two main groups, differentiated primarily by response to the background probe image (P5), and secondarily by the filter’s role in detecting small veins in the blade. In the Compartment Model clustering, there were instead ten clusters with higher separability by layer. Overall, the filter groupings of the Compartment Model were more distinct than the Vein Model, and their detected features were easier to interpret.

Two possible explanations for this difference in cluster structure may be related to differences in overall dataset structure and in spatial structure of classes to be segmented within the images being analyzed. Whereas all model classes show up in every Compartment Dataset image (each a downscaled leaf half), the patch-based implementation of the Vein Dataset is based on a more diverse set of images, many of which exclude particular classes entirely. This structural difference is further reflected in the probes used for autoencoding, where only the Vein Model autoencoding uses class-exclusive probes (e.g., P5 has only NotLeaf class, P3 is the only probe with Fusion class, etc., whereas the Compartment Model autoencoder uses information from probes which each include all four model classes). At the spatial scale of individual input images, however, the clustering differences could be influenced by the distinctive segmentation tasks for the two models. The Compartment Model involves large, connected areas consisting of single classes, whereas the task required of the Vein Model frequently involves interpreting complex images with finely interspersed features (e.g., vein classes should never appear without, at least, the NotVein class nearby). This spatial inseparability of the vascular features themselves may in part account for observed cross cluster responses to vein probe images.

The Compartment Model, with its more layer-separable structure, had clusters that were more easily interpreted as distinct feature-detectors. Because the layers of a neural network operate at different scales, are known to extract increasingly semantically relevant features at later steps, and have distinct magnitudes of gradient and activation values, XAI techniques (such as post-hoc gradient based techniques) are most often applied in ways that do not mix information from multiple layers [27]. Despite this, we experimented with ignoring layer distinctions to see whether functionally interpretable filter groups would span multiple layers. While this was the case, the more interpretable clusters of the Compartment Model suggest that enforcing some degree of explicit layer separation before clustering could be a worthwhile approach. For example, one might perform filter clustering only for specific layers, within each layer independently, or within groups of similar layers (encoder/decoder, layers at adjacent depths, etc.).

### 3.4. Conclusion

This study presents an interpretability analysis of two U-Net segmentation models relevant to crop trait measurement. It presents an approach that identifies functional groups of network filters by embedding and clustering filter activation maps. This technique resulted in functionally supported spatialized representations of network components, which, when combined with the use of authentic and artificial probe images, revealed collections of filters differentially activating in response to specific features. Finally, incorporating this filter clustering approach into Grad-CAM heatmap generation provided insight into three instances of mistaken segmentation, indicating that the understanding generated by our XAI-informed interpretability approach can help guide improvement of U-Net models.

## 4. Methods

### 4.1 Leaf Sample Prep and Image Collection

Leaves from maize genotypes in the Wisconsin Diversity Panel were collected from the OSU Botany Farm research field in Corvallis, Oregon during the day. Following anthesis, the leaf clonally related to the ear was sampled. We selected and imaged ~10-14 cm of leaf tissue including blade and sheath (Fig. 1A; 8-10cm of blade, 2-4 cm of sheath), spanning the major vascular features of the maize leaf. The midvein was excised, dividing each leaf sample into two halves.

Leaves were collected in the field, stapled to paper labels, and deposited in buckets of 70% EtOH. Leaves were cleared of chlorophyll by placing in fresh 70% EtOH in a 60°C oven overnight. Prior to scanning, leaves were stained overnight with 1:3 IKI:H_2_0 [61] to darken the starches in the bundle sheath of the veins for imaging (SFig.1a). Each collected leaf half was trimmed to lay flat during high-resolution imaging on a transilluminating flatbed film scanner (SFig.1b). Leaves were scanned by an Epson Perfection V850 Pro in water with a piece of glass laying on top, imaging the abaxial side of the leaf in black and white at 6400 dpi (SFig.1c). Scanned leaf images were cropped to a single leaf half per PNG image, ranging between 27,000 - 37,000 pixels wide and 9,000 - 18,000 pixels high (Fig.1e).

### 4.2 U-Net Implementation and Training

We implemented the U-Net architecture [12] in PyTorch [62] with minor alterations from the original specification. We used same convolutions (padding = 1) instead of valid convolutions to preserve the image size through the convolutional layers, and added a batch normalization layer [63] between each convolutional layer and the following rectified linear activation function. Both models used the same network architecture with the only difference being the size of the input images (Vein: 512×512, Compartment: 2048×1152) and the number of output classes (Vein: 4, Compartment: 7).

Training data was generated by annotating classes in Adobe Photoshop with a Wacom tablet using the Pencil Tool (Fig.1f). Early training data for each model was annotated entirely from scratch, while later training data was made by correcting the outputs of progressive model iterations.

The original image scans (and their associated annotations) at 6400 dpi are scaled down to 75% before being broken up into 700×700 training patches.

The loss function was cross-entropy weighted by pixel class rarity. Training was performed with the Adam Optimizer, with a learning rate of 0.00035 for the Vein Model and 0.0003 for the Compartment Model.

The training process included various random augmentations applied at each epoch. The Vein Model first crops a 700×700 patch into a randomly positioned 512×512 patch and then has a 25% chance of either retaining the image as-is, flipping it horizontally, flipping it vertically, or applying both horizontal and vertical flips (equivalent to a 180° rotation) (Supp Fig. 2c). The Compartment Model augmentations consisted of a 50% chance to flip the image horizontally.

Models were trained for 150-200 epochs with a batch size of 18 for the Vein Model and a batch size of 2 for the Compartment Model. We used the out-sample Dice score [59] as a metric for selecting an epoch for a suitably well-performing model. Dice score was calculated across pixels in each batch as:

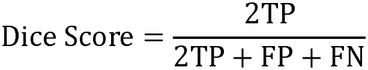

where TP counts True Positive pixel assignments, FP False Positives, and FN False Negatives. The class specific performance metric for each epoch is the average Dice score across all batches. The overall model performance metric for each epoch is the average across the class specific metric.

All model training and inference was done on a desktop workstation with an NVIDIA RTX A6000 GPU (48 GB VRAM).

See Results (2.2) for details on the two datasets and model performance.

### 4.3 Model Inference Pipelines

Vein Model - During inference, a scanned leaf image is scaled down to 75% and broken up into 512×512 patches overlapping one another by 275 pixels on each side. Each patch is run through the segmentation model and then stitched back together into a full image by taking the average of the model confidence scores for pixels where patches overlap to determine the final pixel class. This technique of averaging the model confidences in overlapping patch regions reduces artifactual ‘seams’ which otherwise appear when stitching patches together.

Compartment Model - Scanned leaf images are resized to exactly 2048×1152 pixels for running through the model. The model output is then upscaled to 75% of the original image size to match the final size of the Vein Model inference pipeline output image.

### 4.4 Activation Mapping

For each probe image (real and artificial), activation map images were output for all filters in 9 separate internal layers, as well as for each class in output layer (Fig.3a). Intermediate activation maps were output from the second of two convolutional operations which occur prior to each max pooling or transposed convolution step.

Activation scores for each filter for a given input image were extracted from internal network layers by using PyTorch forward hooks and were min-max normalized across all filters within an individual layer. These scores were then output as 2D images.

All analysis involving activation map images (autoencoders and calculating Mean Activation scores) was done on grayscale images. Activation map images appear in figures using the *viridis* colormap [64] for human readability.

### 4.5 Generating Visualizations Through Activation Maximization

Visualizations were generated with an iterative process optimizing the Mean Activation of a specific filter (or filters) across the pixels of a synthetic image. For visualizations optimized across multiple filters, the objective consisted of the sum of the individual filter activation means:

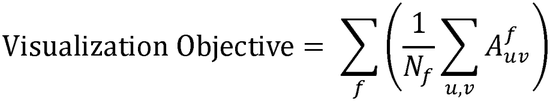

where 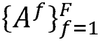 is the collection of activation maps across filters of interest and *N*_*f*_ is number of pixels in the activation map *A*^*f*^, indexed by *u,v*. The optimization process was performed by using Pytorch’s functionality for gradient descent by computing the gradient of the filter activation objective function with respect to the synthetic image pixels.

We implemented regularization techniques to improve feature visualizations by reducing noise and artifacts [38]. A bilateral filter and a brightness/contrast jitter (brightness=0.08, contrast=0.1) were applied at each iteration. An image scaling operation was also applied after the blur operation and before the value jitter at an iteration frequency regulated by the ‘scaling period’ parameter. The scaling operation scales the image up by 5% and then crops it back to 512×512.

Appropriate initial learning rates and regularization parameters varied across different types of visualizations and were determined through empirical experimentation. For individual filters: learning rate of 25 and scaling period of 18. For combinations of all filters in a layer: learning rate of 1 and scaling period of 15. For both combinations of all filters in a cluster and for combinations of filters with high mean activation scores for specific probe images: learning rate of 0.2 and scaling period of 15. For individual output layer classes in the Vein Model: learning rate of 10, scaling period of 15. For individual output layer classes in the Compartment Model: learning rate of 12, scaling period of 15.

Learning rate decay was also used to shorten the optimization steps taken further into optimization. Every 19 iterations, the learning rate decreased by 1.11% of the current learning rate.

Feature visualization optimizations were run for 600 iterations. The process outputs an intermediate image every 19 iterations in addition to the iteration with the highest score.

### 4.6 Convolutional Autoencoders for Filter Activation Map Embedding

We used a basic encoder-decoder convolutional autoencoder architecture (Fig.5) and extracted 128-dimension embeddings from the linear bottleneck. Autoencoder training used a binary cross entropy loss function and the Adam optimizer with a learning rate of 7e-4 (0.0007) and a weight decay of 1e-8. The model with the lowest loss after 200 epochs was selected.

All activation maps were scaled to the same size before being used to train an autoencoder (Vein Model: 128×128, Compartment Model: 512×288). The size used is that of the activation maps in the middle of the encoding and decoding blocks (L2 and L6 as per Fig.3b). Activation maps from layers L0,L1,L7, and L8 were therefore downscaled, while activation maps from layers L3,L4,and L5 were upscaled.

Each autoencoder training example was a five-dimensional stack of activation map images representing the activations of an individual filter on the five separate probe images.

### 4.7 UMAP and Clustering of Filters, Mean Activation Analysis

Display UMAPs were made using the Python umap package [65]. The UMAP for the Vein Model used the default n_neighbors=15 while the Compartment Model used n_neighbors=40. Both UMAPs used min_dist =0.28, n_components = 2 (resulting in a 2D projection of 128D data), unique=True, init=“random”, and default values for the remaining parameters.

HDBSCAN clustering was performed with the Python hdbscan package [66]. First, an alternative ‘clusterable’ UMAP projection was created, using parameter values of n_neighbors=30, min_dist=0.0, n_components=2 for both models. HDBSCAN was run on this clusterable projection with parameter values of min_samples=1, min_cluster_size=100 for the Vein Model and min_samples=40, min_cluster_size=130 for the Compartment Model. The cluster assignments were then visualized as different colors on the original UMAP projection.

For Mean Activation analysis of UMAP clusters, scores across filters for a given input image were calculated by taking the mean of the pixel values (expressed in 0-1 range) of each extracted activation map and represent layer normalized activation map values. These scores were calculated after resizing the activation maps to 128^2^ pixels.

Artificial probes were created manually in Adobe Photoshop to isolate a specific feature/class as much as possible. For artificial probes intended to emphasize a specific anatomical class of vein or leaf compartment, this process consisted of cropping sections of domain images showing the specific class features and placing these sections together into feature-dense composite images.

### 4.8. Grad-CAM

Grad-CAM heatmaps for a class *c* are calculated as the sum of a set of weighted activation maps

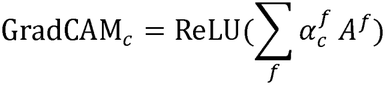

where 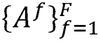 is the collection of activation maps across filters of interest. Each activation map is weighted by the average of the gradient across pixels calculated with respect to some scalar value *t*:

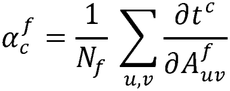

where *N*_*f*_ is number of pixels in the activation map *A*^*f*^, indexed by *u,v*. Prior to summation and ReLU, all gradient weighted activation maps are upsampled to the size of the model input/output (512×512 for Vein Model, 2048×1152 for Compartment Model) using binlinear interpolation.

We used three scalar values for gradient calculation for different purposes. For Grad-CAMs for separate, individual classes, we used the sum of the class score across all pixels in the input image (as in [60], referred to as SEG-GRAD-CAM):

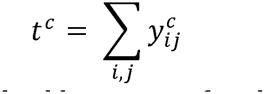

where 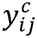 is the segmentation model final logit score for class *c* for pixel *i,j*.

For the contrastive Grad-CAMs (Fig.9,d-g, k-p; SFig.12, d-g), we used the scalar value:

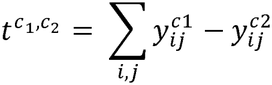

where *c*_*1*_, *c*_*2*_ are the two classes being contrasted.

For the class combination images (Fig.8b,e), the scalar value was the sum across pixels of the sum of all class scores weighted by their softmax value:

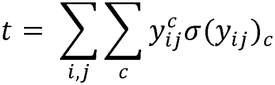

where *σ*(*y*_*ij*_)_*c*_ is the softmax value for class *c* calculated from the output score across classes at pixel *i,j*.

Additionally, for the class combinations, we used the absolute value of the weighted activation maps to capture both positive and negative gradients in one image. Therefore, the class combination heatmaps used:

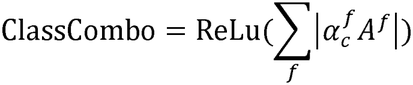

When separate positive and negative component Grad-CAMs are presented, these were calculated by inverting the summed weighted activations prior to taking ReLU and prior to any normalization:

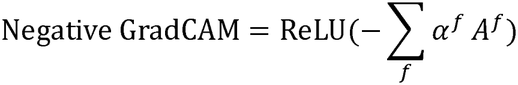

Grad-CAM heatmap values were normalized in two different ways depending on the context. For single-class and Class Combination cluster Grad-CAMs (Fig.8, SFig.10), heatmaps values were normalized across all clusters for each model to allow for inter-cluster comparison. For any layer-based Grad-CAM (Fig.9d,g,k,o,p; SFig.11a,c; SFig.12d), values were normalized within each image/layer. For contrastive cluster Grad-CAMs (Fig.9e,f,l-n; SFig12.e-g), values were normalized within each image to allow fairer comparison with image normalized layer Grad-CAMs. We used min-max normalization to make all heatmap values within the included set fall between 0 and 1 prior to image output:

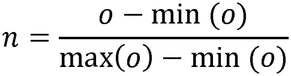

where *o* represents the set of original values (taken across a set of heatmaps or across one individual heatmap as described above) while *n* represents the set of normalized values.

Grad-CAM heatmaps were visualized using the Turbo colormap [67].

## 5. Code and Dataset Availability

Model code, interpretability code, training data, and trained models are available at https://www.github.com/druggiero/VeinSegmentation. Raw image data and annotations are available at USDA Data Commons (pending approval).

## 6. Author Contributions

DR: Conceptualization, Data curation, Formal analysis, Funding acquisition, Investigation, Methodology, Software, Visualization, Writing – original draft, Writing – review and editing JF: Project administration, Supervision, Writing – review and editing SL: Conceptualization, Funding acquisition, Investigation, Project administration, Resources, Supervision, Writing – review and editing

## 7. Acknowledgments

DR is supported by USDA National Institute of Food and Agriculture fellowship 2024-67011-42999. SL is supported by NSF grant IOS-2211434 and USDA NIFA grant 2023-67013449 44037. JF is supported in part by the Oregon Agricultural Experiment Station with funding from the Hatch Act capacity funding program, award numbers NI25HFPORE00216B, from the USDA National Institute of Food and Agriculture.

Thank you to undergraduate research assistants Mr. Nickson Wang, Mr. Pasquale Hendrawinata, Ms. Sativa Maciel and Ms. Melissa Cochran for assistance with leaf scanning and model development. Thanks to members of the Leiboff Lab for help planting and maintaining the maize nursery where all samples were collected. Thank you to Mr. Leslie Harris for assistance with leaf sample collection. We thank Ms. Zuzana Vejlupkova for obtaining seed used in this study. Seeds were graciously provided through the USDA NPGS. We also thank George Chuck and Molly Megraw for their helpful comments.

