## Supplemental Figures for "Functional clustering of U-Net filters as an explanatory method for segmentation models of maize leaves and vasculature"

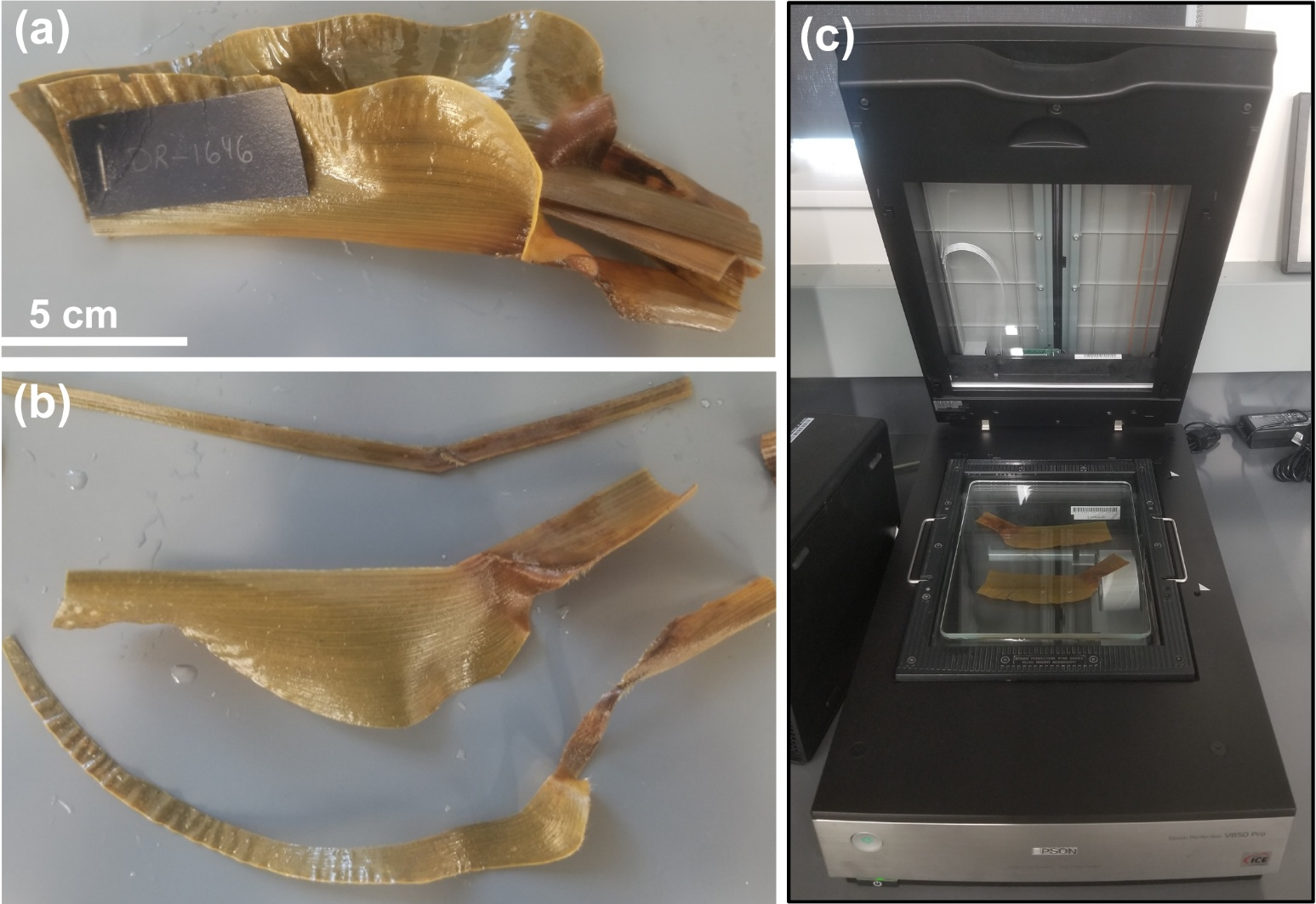

**Supplemental Figure 1: Sample preparation of stained leaves and imaging on film scanner. (a)** Bundle of collected leaf samples after clearing in 70% EtOH and staining in IKI to help differentiate the vasculature in the intact leaf. **(b)** Sample is further trimmed, removing residual midrib (top) and outside margin (bottom) to lay flat during imaging. **(c)** Two halves of leaf sample are imaged on Epson film scanner, mounted in water and held flat by piece of glass. Abaxial side is captured by scanner.

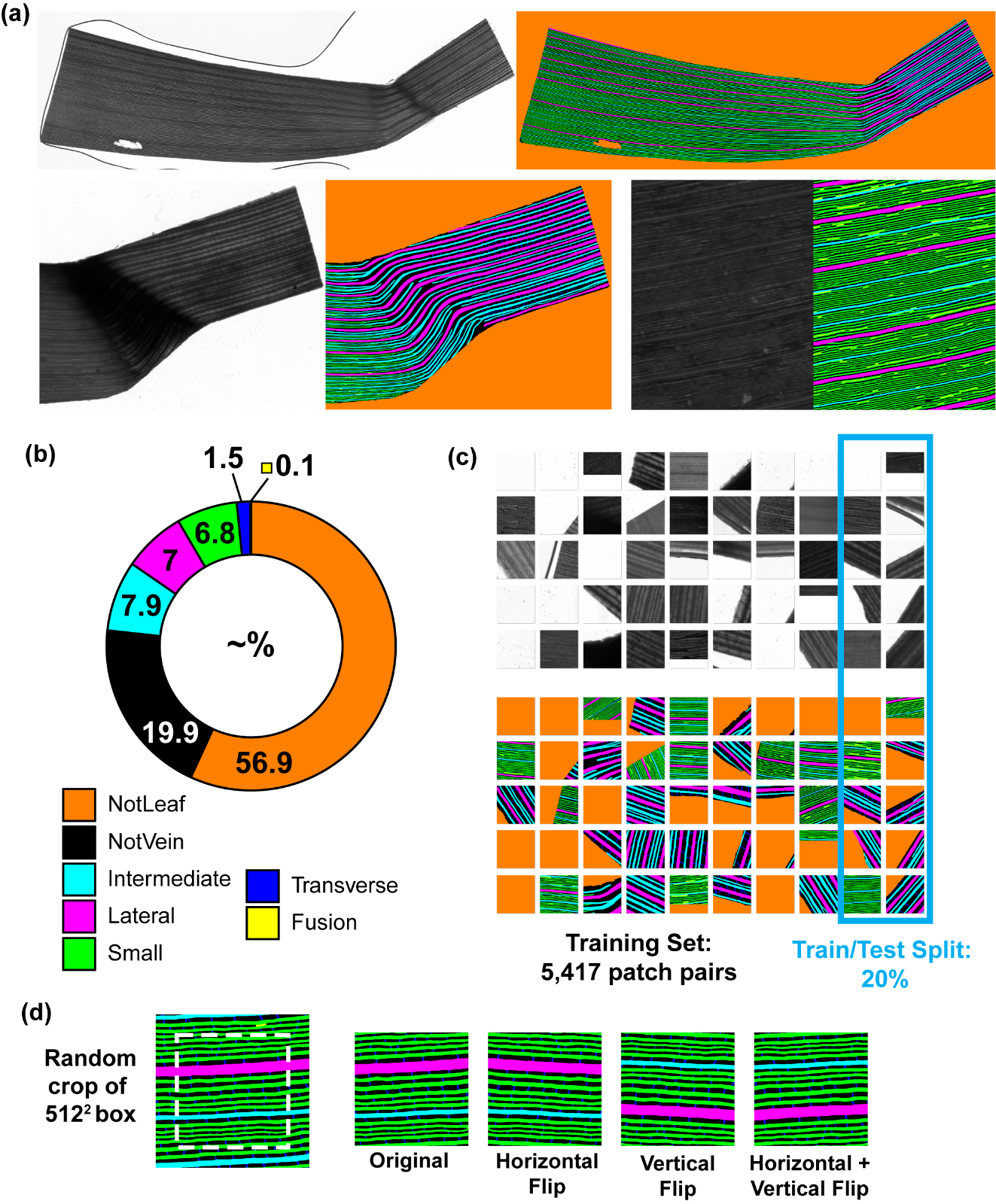

**Supplemental Figure 2: Vein Dataset—high-resolution, multi-class annotated images are broken into patches used for training. (a)** Examples of training data image and mask pairs prior to breaking into patches. Training data consisted of both full leaf images (top) as well as targeted, area-specific samples (bottom, sheath and blade image samples). **(b)** Pixel percentages for each class in training set. NotLeaf (orange) takes up 56.9%, whereas Fusion (yellow) is very rare at ~0.1%. **(c)** Annotated images are broken into 5,417 individual 700^2^ pixel patch pairs, with 20% reserved as hold-out test set for performance evaluation during training. **(d)** Random dataset augmentations during training extend dataset variation over training epochs. A random 512^2^ crop of each 700^2^ patch is taken each epoch, and then one of four random flip transformation options is applied.

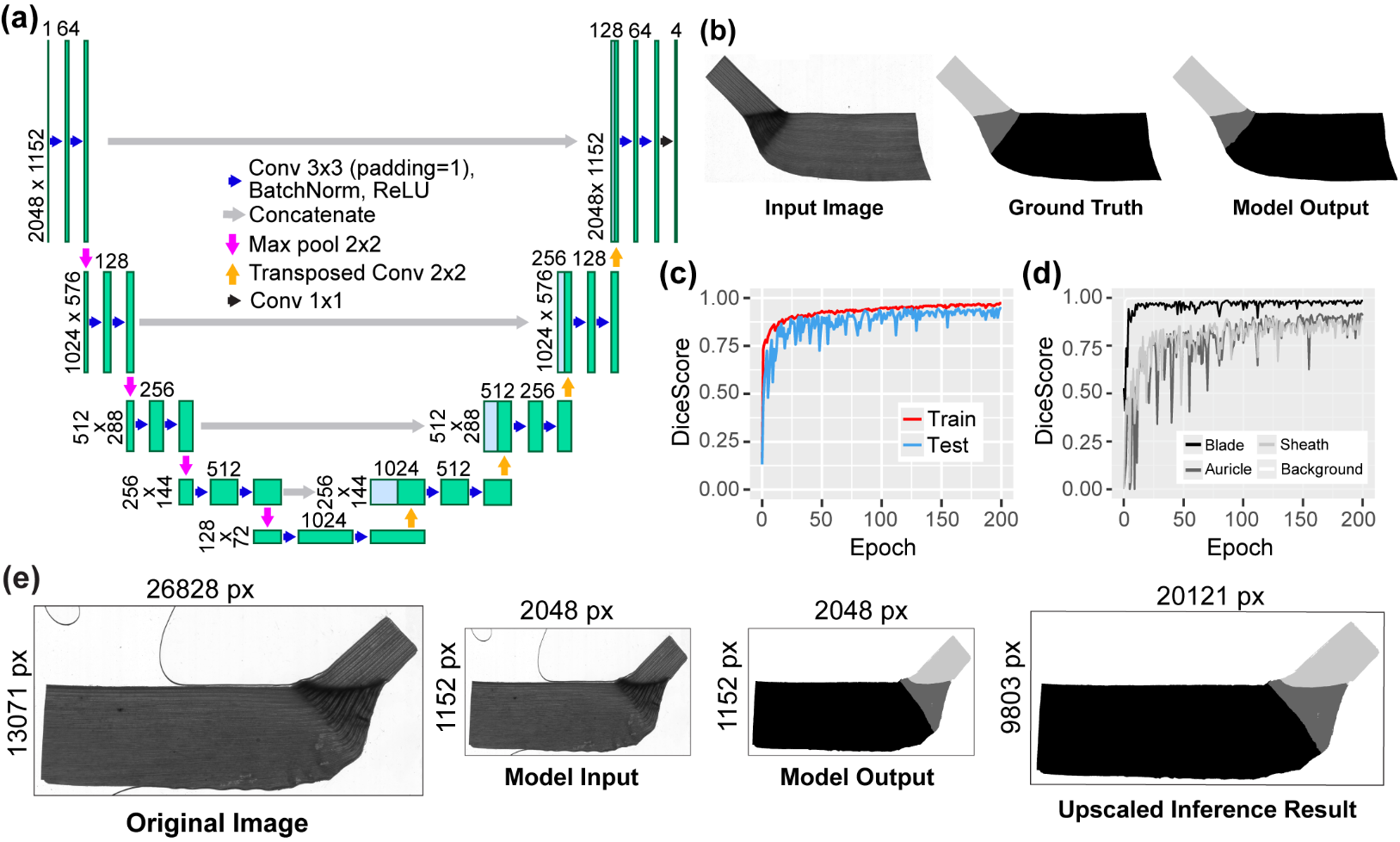

**Supplemental Figure 3: Compartment Model U-Net segments 4 classes for leaf compartment labeling. (a)** U-Net architecture used for compartment model takes a single channel 2048x1152 image and outputs a 4-channel segmentation mask. **(b)** 2048x1152 network input image, ground truth training data image, and trained model output shows successful segmentation. **(c)** Average Dice score for Train and Test set over training epochs. **(d)** Dice score for Test set of individual classes over training epochs show that Sheath and Auricle classes are most difficult for model to identify. **(e)** During inference, full sized scanned image is resized to 2048x1152 pixels and then passed through the model. The output segmentation mask is then rescaled back up to 75% of the original image size to match the scale of the Vein Model inference output.

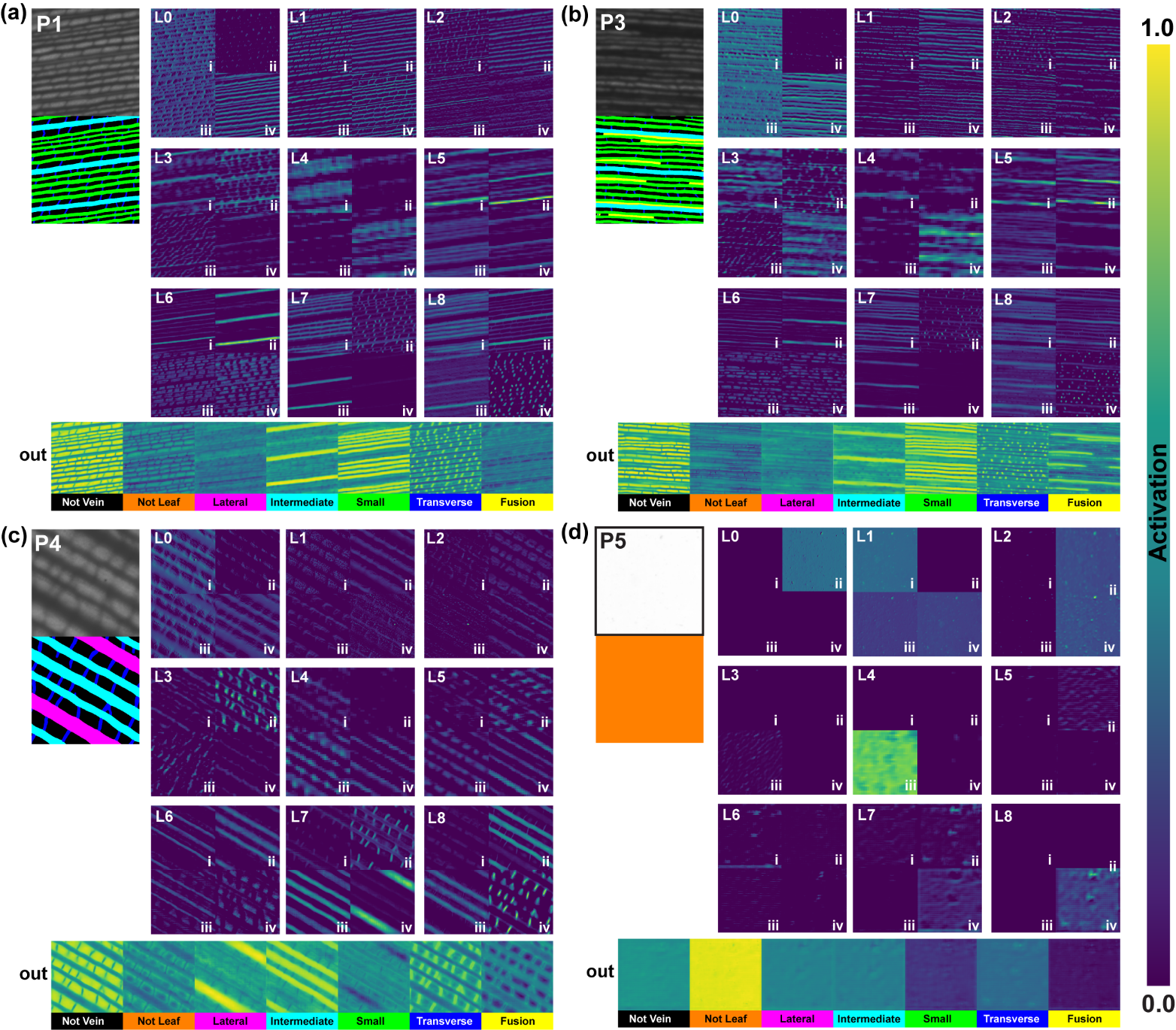

**Supplemental Figure 4: Probe activation maps for P1, P3, P4, P5 show activation patterns of same set of filters over different input contexts. (a)** Probe 1 (P1) image, masks, and activation maps. **(b)** Probe 3 (P3) image, mask, and activation maps. **(c)** Probe 4 (P4) image, mask, and activation maps. **(d)** Probe 5 (P5) image, mask, and activation maps. Filters i-iv from each layer (L0-L8) are the same filters as shown for P2 in Fig. 3c. Activation maps for each of the seven output classes retrieved at the output layer (out). Probes were selected for diversity and mixture of classes represented: Small/Intermediate/Transverse veins in blade (P1), Small/Intermediate/Transverse/Lateral veins in blade (P2), Small/Intermediate/Transverse/Fusions in blade (P3), Intermediate/Lateral/Transverse veins in sheath (P4), and NotLeaf background glass (P5).

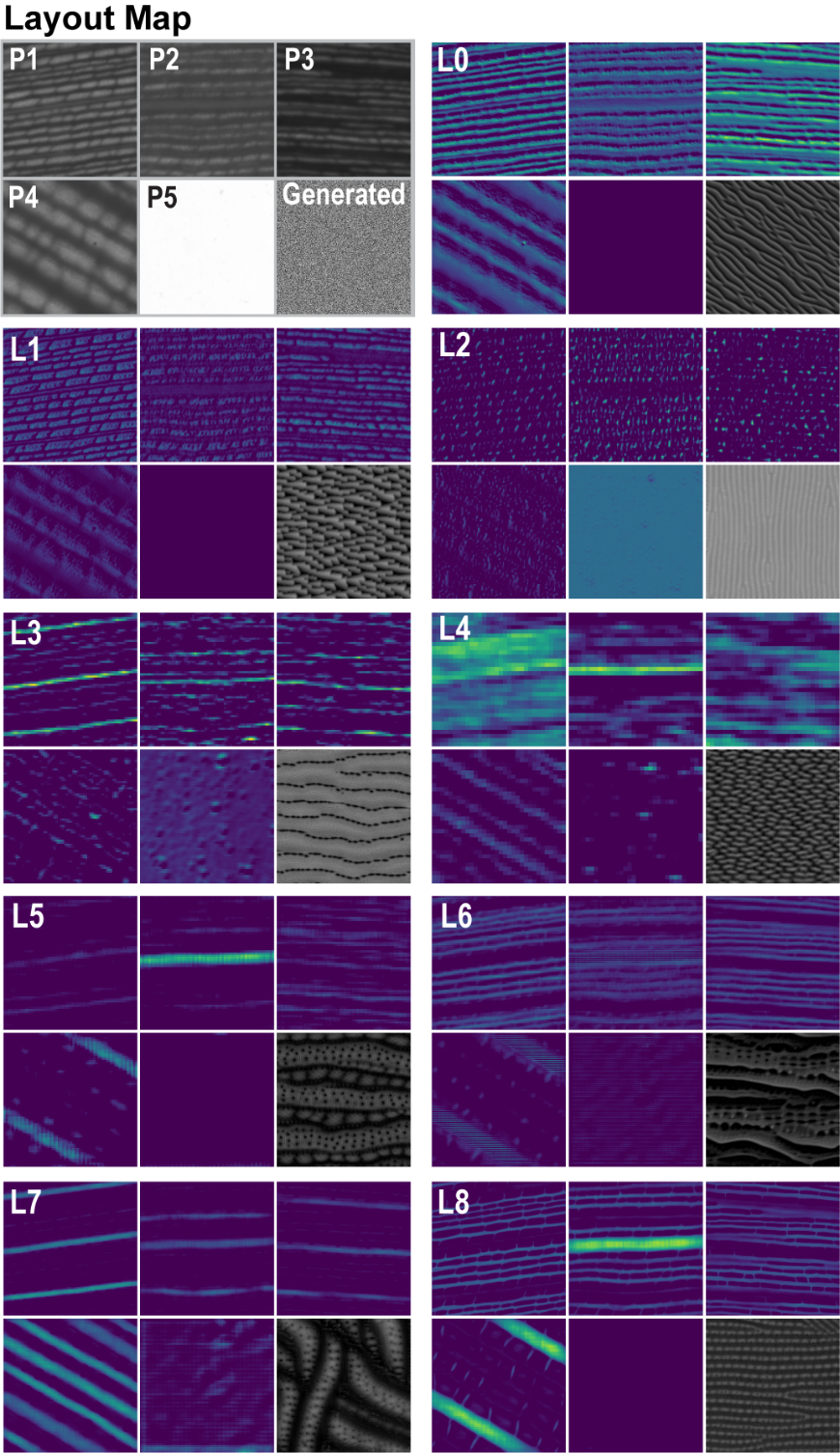

**Supplemental Figure 5: Comparing activation maps and generated feature visualization shows filter specificity reflected in generated images.** Activation maps for five probes (P1-P5) and generated feature visualization given for single example filter from each layer. (L0-L8) Comparing maps from one filter across probe images shows filter specificity, while comparing activation maps to the generated visualization shows how features detected in activation maps are reflected in features present in the generated visualizations. For example, the filter from L5 activates in response to the lateral veins present in P2 and P4, and the generated visualization shows thick horizontal stripes resembling lateral vein features.

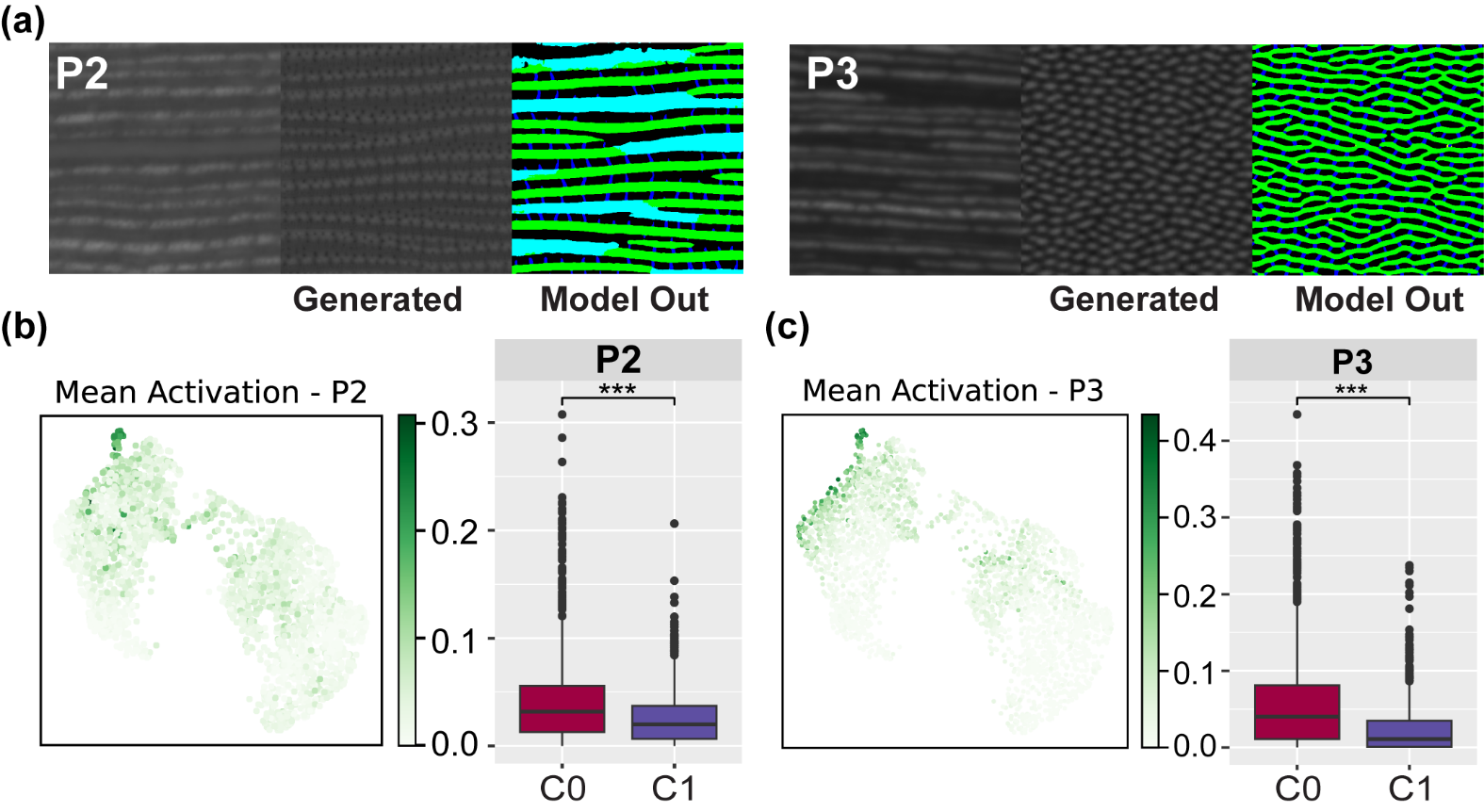

**Supplemental Figure 6: Mean Activation Analysis for Vein Model Probes P2 and P3. (a)** Input probe images (subpanel left), generated visualizations of top 2% of filters by Mean Activation for each input probe (aubpanel center), and model output segmentation of generated visualization (subpanel right) for real probe images P2 and P3. (b,c**)** UMAPs colored by filter Mean Activations on probe (left), boxplots comparing filter Mean Activations between each cluster (right), Mean Activation from both P2 **(b)** and P3 **(c)** show C0’s greater response to small vein features found in the blade.

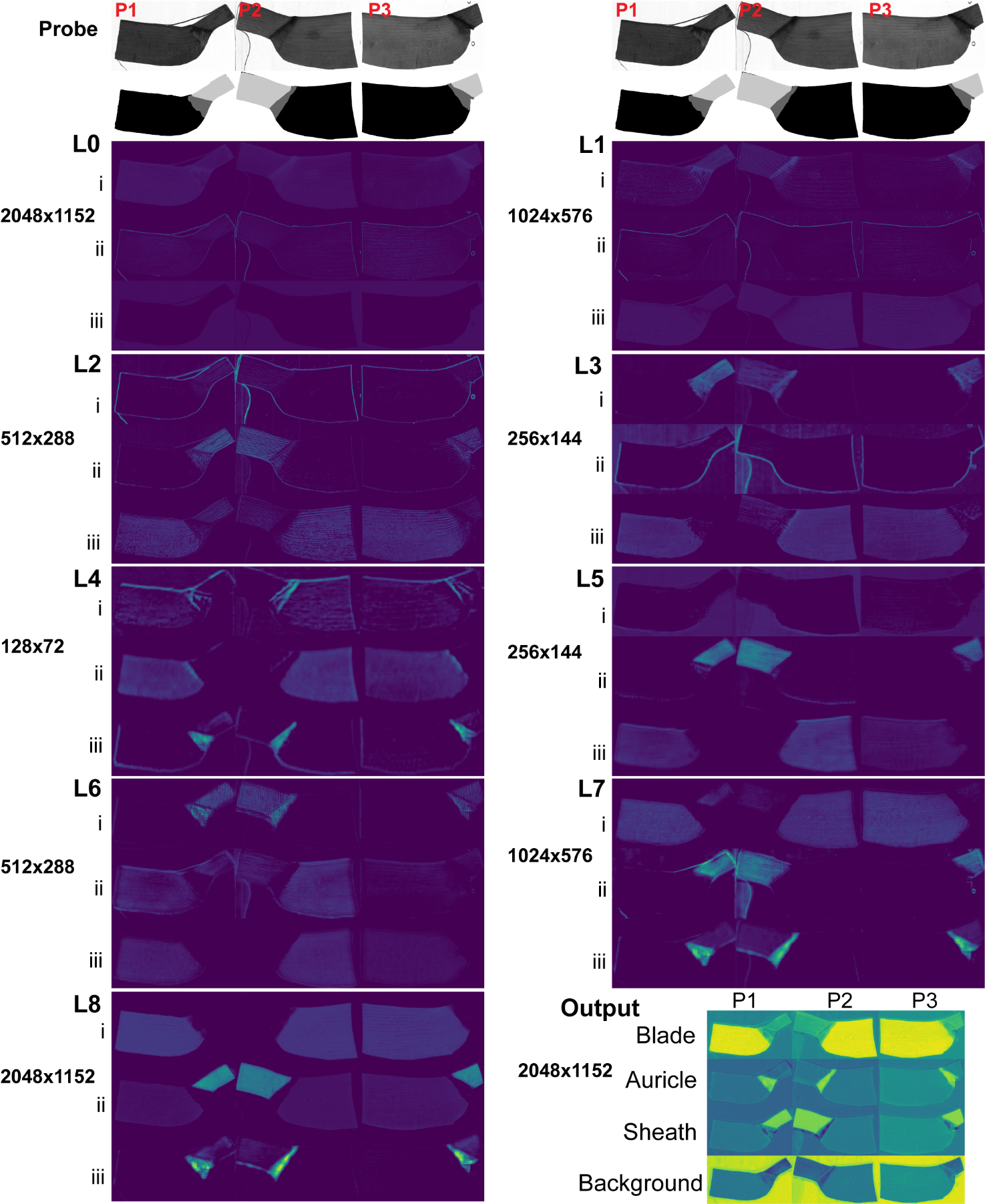

**Supplemental Figure 7: Activation maps for Compartment Model probe images through network layers show increasing specificity of response to specific leaf compartments.** Activation maps of three example filters (i-iii) from each layer (L0-L8) for the three compartment probe images (top, P1-P3). Earlier layers more likely to highlight low level features such as edges (L2i, L3ii), whereas filters in later layers respond strongly to specific leaf compartments (L5ii, L7iii, L8,i). Activations for final output layer for 4 segmentation classes also shown (Output).

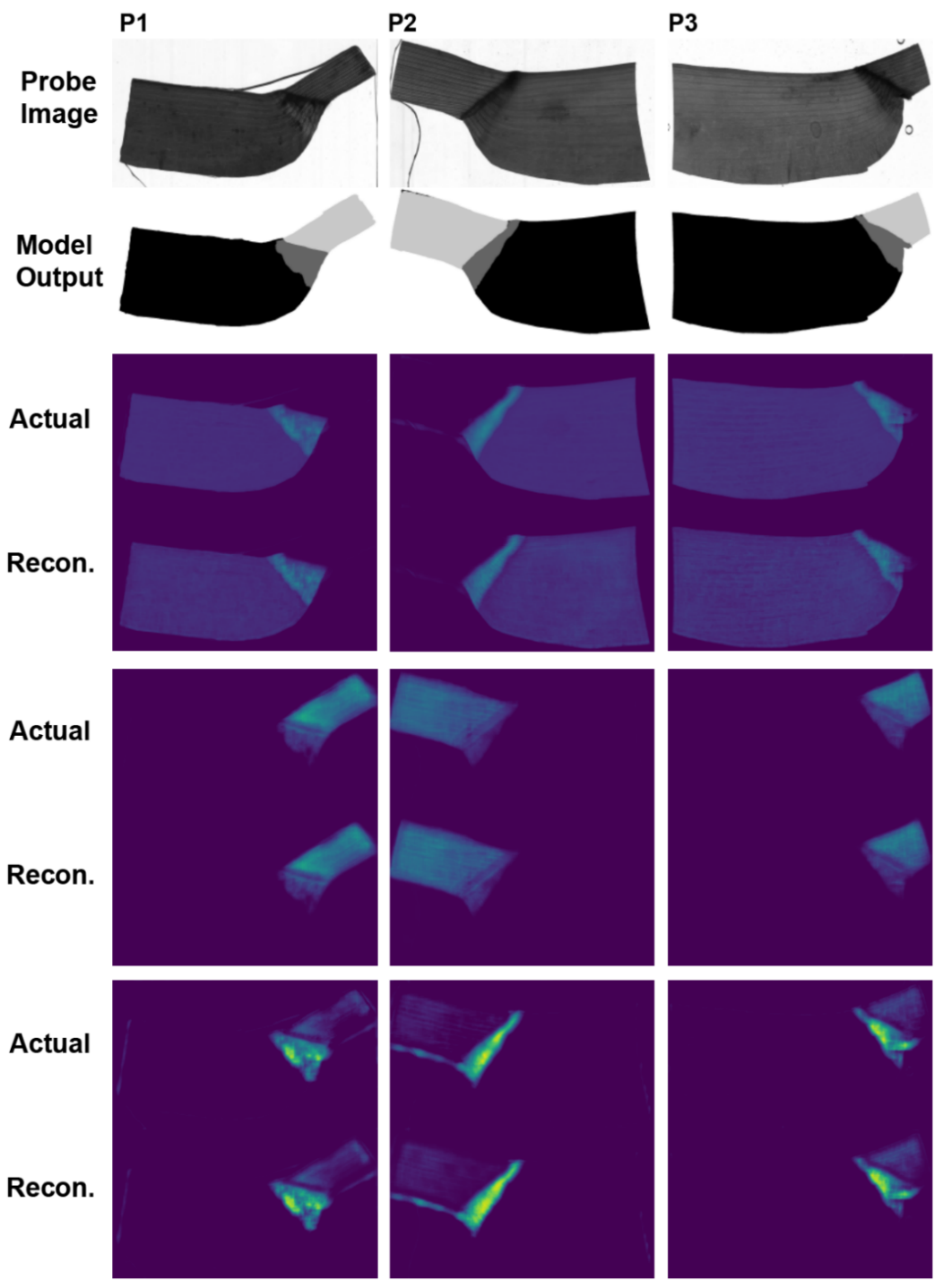

**Supplemental Figure 8: Convolutional autoencoder reconstructs Compartment Model activation maps.** Examples of actual and reconstructed activation map images for the three Compartment Model probe images (P1-P3) demonstrate autoencoder’s ability to embed and recreate input images. All Compartment Model activation maps resized to 512x288 for autoencoder embedding.

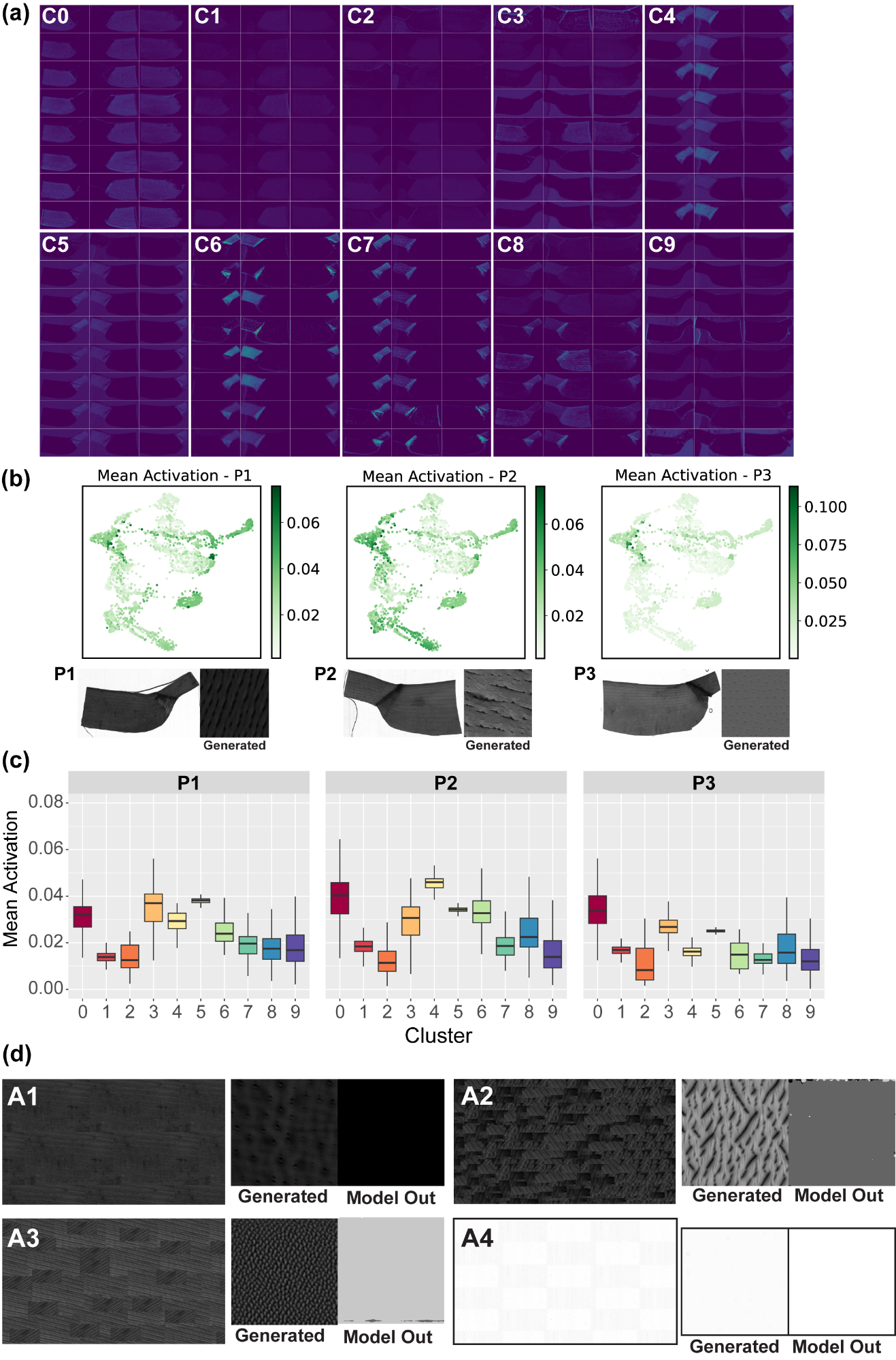
**Supplemental Figure 9: Supplementary materials for Compartment Model cluster and Mean Activation analysis. (a)** Random filter activation maps from each of the 10 Compartment Model clusters for each of the three probe images. Highlighted regions of images vary between clusters, with clear cluster preference for certain features (e.g., C0 activates on blade). **(b)** Mean Activation UMAPs, probe images, and generated visualizations for probe image P1-P3. Probes selected for having average representation of blade and sheath (P1), larger sheath (P2), and larger blade (P3). UMAPs show response over all areas of the network for each probe, which contains all classes in each image. Generated visualizations for probes P1-P3 mimic overall image brightness. **(c)** Boxplots comparing Mean Activation per cluster for probes (P1-P3). Overall signature of cluster activations is largely similar between probes, with most salient difference between activation of C4 (which responds to artificial probes isolating Auricle, Sheath, and Background). **(d)** Input artificial probe images (subpanel left), generated visualizations of top 2% of filters by Mean Activation for each input probe (subpanel center), and model output segmentation of generated visualization (subpanel right) for artificial probe images A1 (blade), A2 (auricle), A3 (sheath), A4 (background).

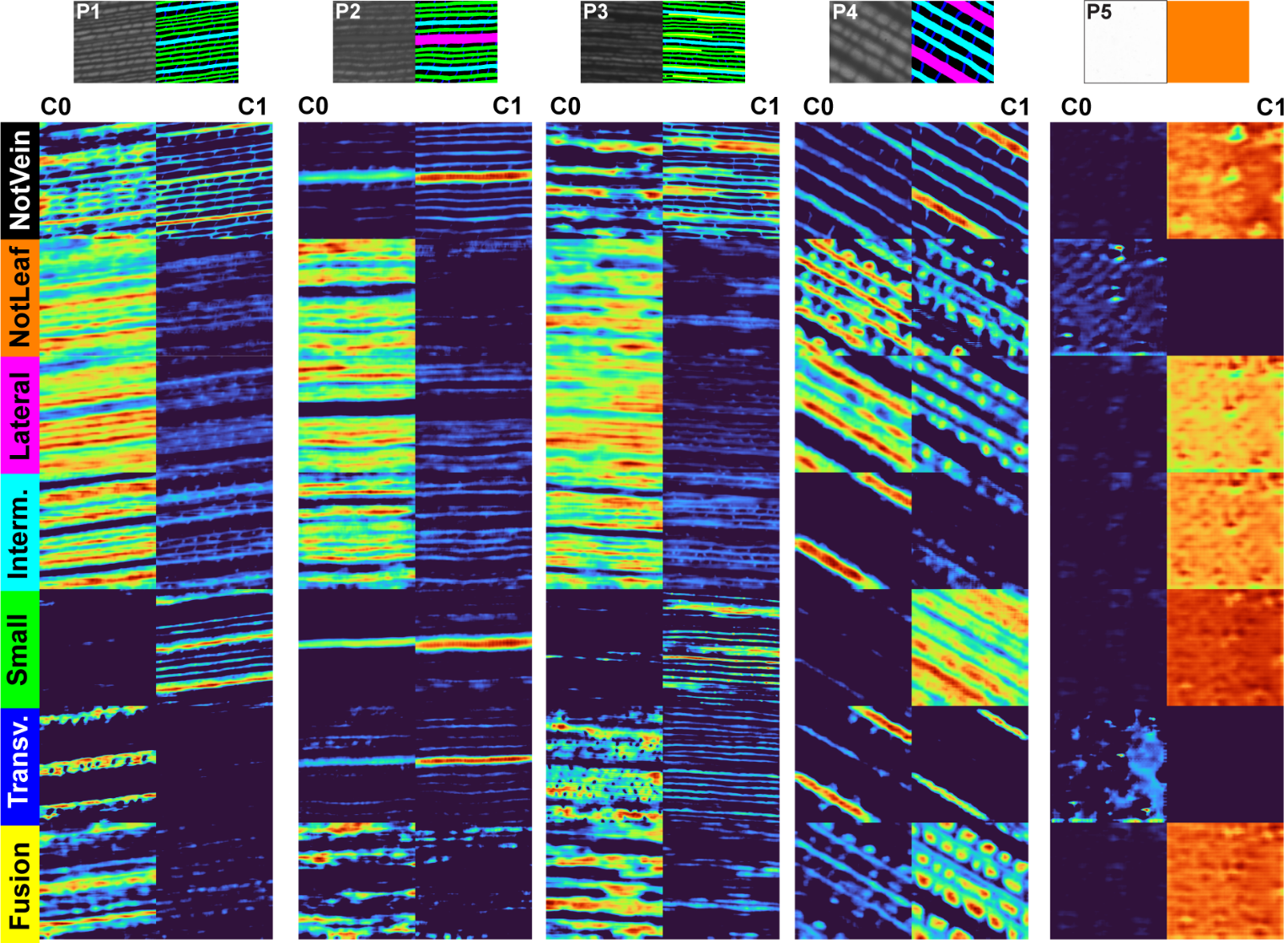

**Supplemental Figure 10: Negative gradient Grad-CAMs for Vein Model shows difference in feature sensitivities between clusters.** Negative gradient cluster Grad-CAMs for each Vein Model probe image (P1-P5) show features that each cluster is sensitive to in class suppressive contexts (e.g., increases in these activations ultimately have negative effect on class output score). For all three blade probes (P1-P3), C0 displays more sensitivity to small vein features than C1 (see NotLeaf, Lateral, and Intermediate rows). Colormap: blue to red rainbow spectrum mapping low to high sensitivity (relative) with respect to a negative gradient.

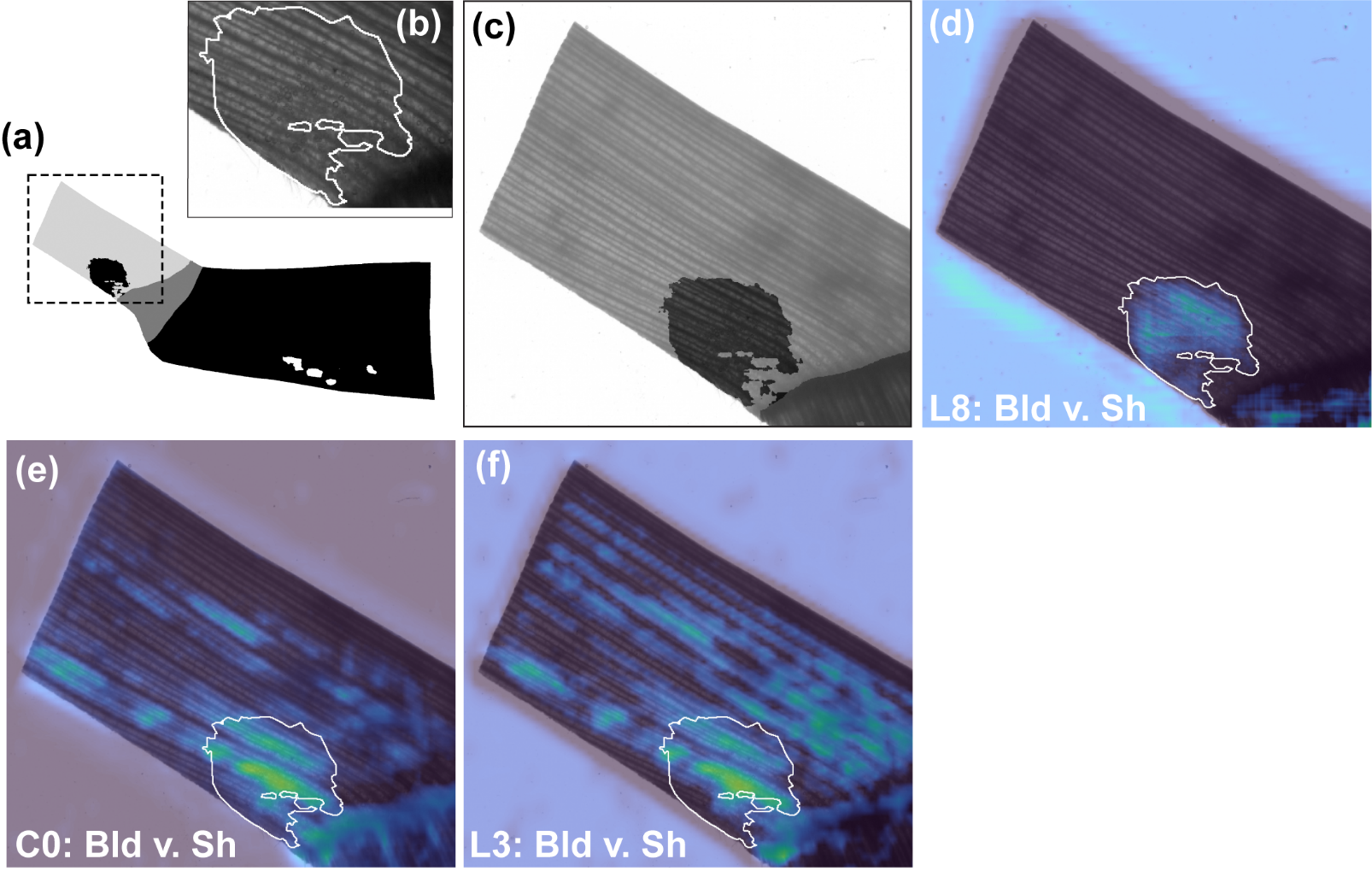

**Supplemental Figure 11: Case Study 2 shows another incorrect segmentation where a blade detecting cluster is sensitive to areas between lateral veins.** All pictured Grad-CAMs calculated using contrasting Blade vs. Sheath scores. **(a)** Segmentation mask and inset box for (c). Small portion of sheath region is incorrectly segmented as Blade. **(b)** Detail of incorrectly segmented region inside mask boundary (white). **(c)** Inset with segmentation overlaid with original leaf scan. **(d)** Late-layer (L8) Grad-CAM redundantly highlights the same region as the output segmentation mask. **(e)** Blade-detecting cluster (C0) Grad-CAM specifically highlights the regions between the lateral veins, where the intermediate veins appear dense. **(f)** Intermediate-layer (L3) Grad-CAM shows similar sensitivity pattern to C0.

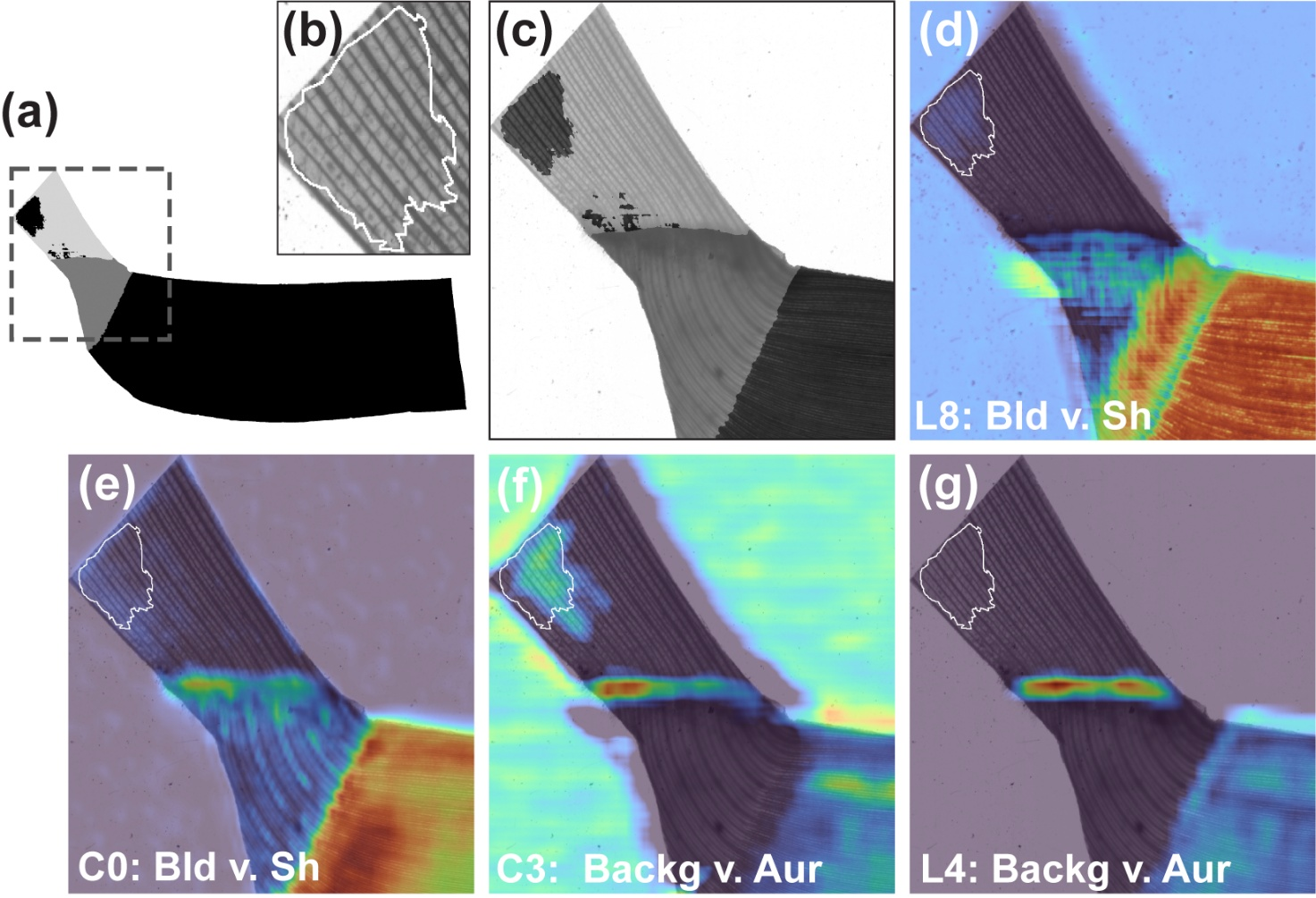

**Supplemental Figure 12: Case Study 3 shows misattributed segmentation where cluster Grad-CAMs suggest a distinct explanation for Blade/Sheath confusion. (a)** Case Study 3: Region of sheath incorrectly segmented as Blade. Box, inset region for (c). **(b)** Detail of incorrectly segmented region within mask boundary (white). **(c)** Inset showing segmentation mask overlaid original leaf scan. **(d)** Late-layer (L8) Grad-CAM contrasting Blade vs. Sheath scores redundantly highlights same region as output segmentation mask. **(e)** Blade-detecting cluster (C0) Grad-CAM contrasting Blade vs. Sheath does not highlight area between lateral veins, suggesting the features causing incorrect segmentation are different from in Case Studies 1 and 2. **(f)** Cluster Grad-CAM for background-responsive C3 contrasting Background vs. Auricle scores shows sensitivity to region within incorrect mask boundary. **(g)** Intermediate layer (L4) Grad-CAM contrastive for Background vs. Auricle class scores does not show sensitivity to same region highlighted in C3 heatmap. All contrastive Grad-CAM heatmaps here normalized on a per image basis.
